# Recurrent introner turnover within *Micromonas pusilla* populations shapes intron evolution and gene function

**DOI:** 10.64898/2026.12.01.770583

**Authors:** Chris Condon, Alex Kramer, Andrea Galvez, Justin Cullen, Jodie Jacobs, Sebastian Sudek, Chris Vollmers, Scott W. Roy, Alexandra Z. Worden, Manuel Ares, Russ Corbett-Detig

**Affiliations:** Genomics Institute, University of California, Santa Cruz; Department of Biomolecular Engineering, University of California, Santa Cruz; Monterey Bay Aquarium Research Institute, Moss Landing, CA; Department of Biology, San Francisco State University, San Francisco, CA 94132; Marine Biological Laboratory, Woods Hole, MA; Department of the Geophysical Science, University of Chicago, IL; Department of Molecular and Developmental Biology, University of California, Santa Cruz

## Abstract

Spliceosomal introns vary dramatically in abundance across eukaryotes, yet the processes governing intron gain, loss, and persistence remain poorly understood. Here, we investigated the population-level dynamics of DNA transposons that create introns, known as introners, in thirteen geographically diverse isolates of the marine picoeukaryote *Micromonas pusilla*. Using short-read genome sequencing, comparative genomics, long-read isoform sequencing, transcriptomics, and population-genetic modeling, we found two deeply diverged populations differing approximately fourfold in introner abundance and shared few orthologous insertion sites, indicating extensive lineage-specific turnover. Nevertheless, introners accumulated in similar broad genomic regions and functional categories in both populations, suggesting conserved genomic constraints on insertion or retention. Within the introner-rich population, the presence-absence frequency patterns among polymorphic introners supported ongoing gains as well as losses, with introners lost at nearly twice the rate of canonical introns. Introner polymorphisms were associated with elevated recombination rates but not with recent selective sweeps. Comparing orthologous genes, each additional introner was associated with 24% more alternative isoforms, with retained-introner isoforms introducing premature stop codons in 92% of cases. Moreover, introner-containing genes produced more transcripts predicted to undergo nonsense-mediated decay. Introners were depleted from genes involved in core ribosomal and transcriptional functions, consistent with purifying selection against insertions in essential highly expressed genes. Together, these results show that introner landscapes reflect recurrent mobility filtered by genome architecture, molecular consequences, and host selection across short evolutionary timescales in Nature.

## Introduction

Spliceosomal introns are ubiquitous features of eukaryotic genomes that shape gene structure ^1^, enable alternative splicing ^2^, and modulate gene expression ^3^. Despite their ancient origins and fundamental roles in gene function, intron numbers vary dramatically across lineages, from nearly intron-free genomes in various lineages including microsporidia to highly intron-dense genomes in vertebrates, plants, and diverse fungi and protists ^1,4^. Even among closely related species, intron content can differ markedly, often reflecting lineage-specific bursts of intron gain ^5–7^ and variation in rates of gain and loss ^8^. Understanding the population-level dynamics that generate this variation remains a central challenge in genome evolution.

Introners, transposable elements (TEs) that create functional spliceosomal introns upon insertion into exons, represent one mechanism capable of generating rapid, genome-wide intron gain ^6,7,9,10^. Introners have been proposed as a major driver of episodic intron proliferation events ^6^. Introner families are typically short and nonautonomous, while their removal by splicing permits insertion into coding regions without necessarily disrupting the encoded protein ^11^. Recent comparative genomic surveys have revealed that introner-derived introns are present in ∼2.5% of surveyed eukaryotic species, spanning over 1.7 billion years of evolutionary history ^12,13^. However, these large-scale surveys capture all recognizable introners and may therefore be dominated by introners that have fixed within a lineage, many of them possibly millions of years ago. The real-time population dynamics of introner gain and loss that determine whether insertions fix, persist as balanced polymorphisms, or are rapidly purged, remain poorly characterized.

The marine picoeukaryote *Micromonas pusilla* harbors one of the most introner-dense genomes yet characterized, with thousands of introner insertions distributed across its compact ∼22 Mb genome ^7,10,14^. This is in contrast to other species within the order Mamiellales including other *Micromonas* species where fewer, if any, introners have been detected, and where intron densities genome-wide are quite low. Interestingly, introner sequences found in other *Micromonas* species themselves appear to be different from those in *M. pusilla* ^11^. Although RNA-seq provides evidence for splicing of most *M. pusilla* introners, introner insertion can affect splicing of nearby introns and, in some cases, alter the resulting mature transcript, suggesting that imperfectly processed insertions may impose transcriptional or splicing-associated costs, or even potentially benefits, on their host ^7,13^. However, the population-level consequences of these molecular effects regarding whether introner insertions experience purifying selection, drift to fixation, or exhibit more complex dynamics have not been systematically examined. Furthermore, the relationship between introner load and organismal fitness, and whether different introner abundances reflect stable equilibria or transient states, remains unknown.

Here, we characterize introner population dynamics across 13 geographically diverse *M. pusilla* isolates coming from the Mediterranean Sea, North Atlantic, North Sea, English Channel, South Pacific and Gulf of Mexico. Specifically, we performed whole-genome sequencing, long-read isoform sequencing, and population genetic analysis on these isolates. Our results reveal two deeply diverged populations differing four-fold in introner abundance, yet exhibiting highly similar introner insertion site preferences across genomic regions and functional gene categories. Within the introner-rich population, we observe active introner turnover characterized by a distinctive U-shaped allele frequency spectrum likely reflecting ongoing gains and losses, and we demonstrate that introners are preferentially located in regions with higher recombination rates. Using generalized linear models integrating RNA-seq and long-read isoform data across three strains, we quantify the functional consequences of introner presence where each introner increases transcript isoform diversity by 24%, with introner-containing genes showing elevated rates of nonsense-mediated decay (NMD). Together, these findings reveal the multi-scale evolutionary forces shaping introner dynamics, from the immediate molecular costs driving purifying selection to the recombination-mediated processes facilitating both insertion and deletion over ecological timescales.

## Results and Discussion

### Population Structure

Genome-wide variation of 13 isolates (Table S1) reveals two deeply diverged populations of *M. pusilla*. We generated a high-quality long-read assembly for the more divergent isolate RCC1749 using Oxford Nanopore sequencing and constructed local *de novo* assemblies for all remaining isolates by integrating SNP and structural variant calls against the CCMP1545 and RCC1749 references (see Methods). We constructed a pangenome graph from these assemblies with minigraph-cactus ^15^, extracted variants in VCF format using CCMP1545 as reference, and classified SNPs into synonymous, nonsynonymous, and four-fold degenerate sites for population genetic analysis. Across the 13 isolates, Illumina sequencing generated 529.6 million paired-end read pairs (median, 26.0 million per isolate; range, 19.6–217.3 million; Table S2). The joint call set contained 876,278 biallelic SNPs genome-wide and 791,466 after excluding chromosome 2. This set represented 4.0% of analyzed nucleotide positions and comprised 239,929 nonsynonymous, 315,214 synonymous, and 236,323 noncoding SNPs, including 180,869 SNPs at fourfold-degenerate sites. Across the fourfold-degenerate analysis set, mean per-isolate genotype depth ranged from 15.9× to 203.3× (median, 140.8×), and genotypes were called at 93.0 to 99.3% of sites per isolate (median, 99.0%).

Multiple lines of evidence indicate that these populations have experienced long-term genetic isolation. The folded site-frequency spectrum contains 129,615 sites fixed for alternate alleles between populations but only 86 shared polymorphisms, indicating minimal recent gene flow (Fig. 1a). Maximum-likelihood phylogenetic reconstruction and principal component analysis of fourfold degenerate (4D) SNPs likewise separate the 13 isolates into two deeply diverged populations with 100% bootstrap support (Fig. 1b; Fig. S1a,b). Consistent with this pattern, demographic modeling with moments ^16^ supports an ancient population split (∼14.3 million generations; mutation rate estimated from ^17^), subsequent reductions in effective population size in both lineages, and an extremely low migration rate (6.0 × 10⁻¹¹ migrants per generation) (Fig. 1c).

**Figure 1:**
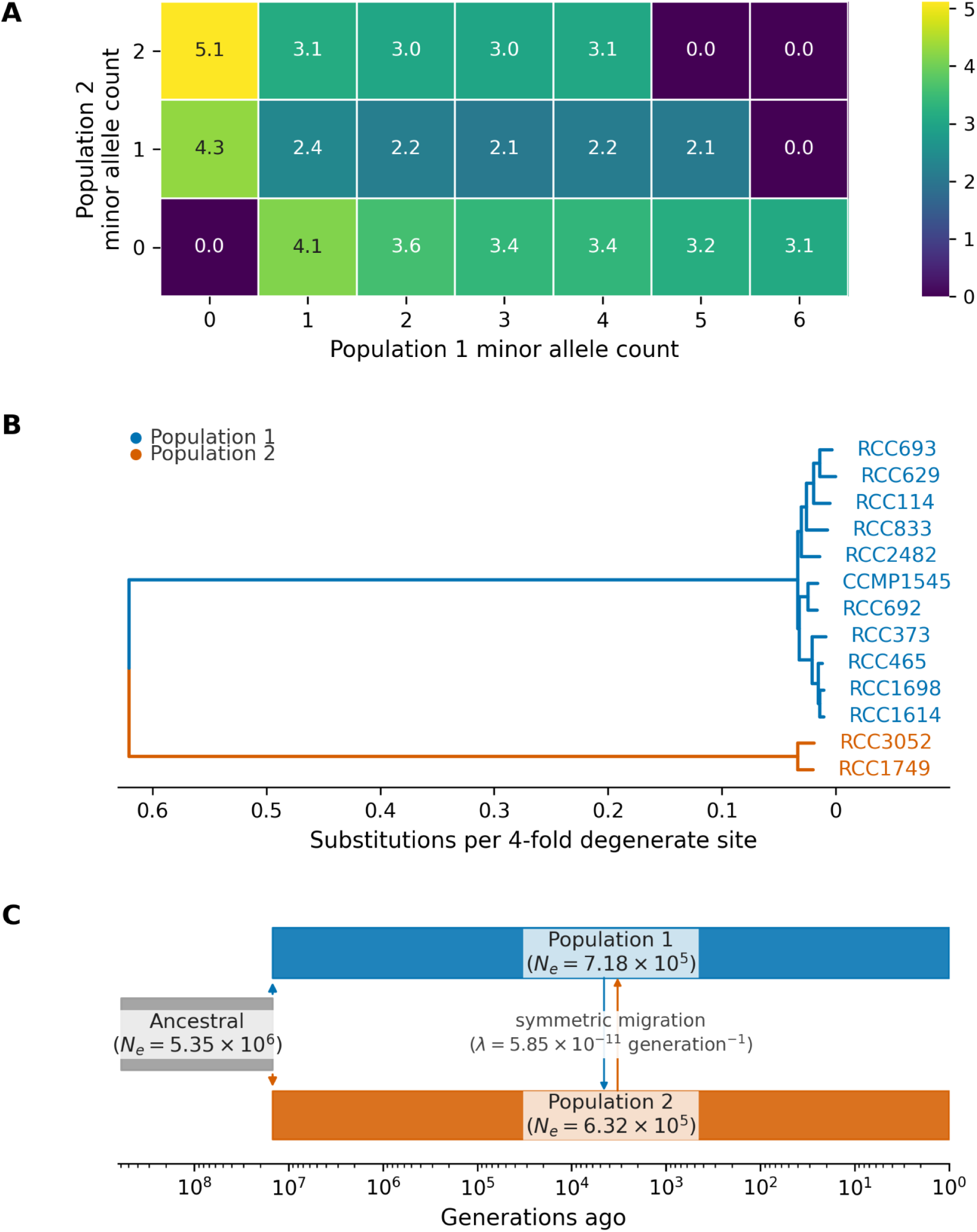
Population structure and demographic history of *Micromonas pusilla*. (A) Folded joint two-dimensional allele-frequency spectrum for Populations 1 and 2 based on fourfold-degenerate SNPs; numbers indicate log-scaled allele counts and color intensity indicates the number of variants in each allele-count bin. (B) Maximum-likelihood phylogeny inferred from fourfold-degenerate SNPs, rooted using Population 2, showing the genetic separation between Populations 1 and 2. (C) Best-fitting two-population split-with-migration demographic model, illustrating the inferred population divergence and subsequent gene flow.

Within Population 1, patterns of linkage disequilibrium indicate an actively recombining population largely suitable for population genetic analyses. Linkage disequilibrium decayed rapidly from an initial r^2^ of 0.47 to a background of 0.14 (Fig. S1c), while Tajima’s D (-0.45) indicated a modest excess of rare variants consistent with the effects of linked selection or recent population expansion. Together, these patterns indicate that Population 1 behaves as a recombining population with sufficient haplotypic variability to facilitate subsequent population genomic analyses.

### Comparison of two divergent *M. pusilla* assemblies

Despite their deep sequence divergence, the two populations retain extensive chromosome-scale synteny. Whole-genome alignment between the CCMP1545 (Population 1) and RCC1749 (Population 2) assemblies (Table S3) shows 90.7% average nucleotide identity, with 72% and 82% of the two genomes assemblies producing a one-to-one alignment, respectively. Nineteen of 21 chromosomes exhibit clear one-to-one syntenic relationships (Fig. 2), indicating that most divergence has accumulated without large-scale chromosomal restructuring. The primary exception is chromosome 2, which contains the mating-type region, a non-recombining region spanning 1.68 Mb, or 77.5% of the chromosome. This region is extensively rearranged and incompletely aligned. 1.11 Mb (66.2%) is covered by one-to-one MUMmer alignments to the orthologous RCC1749 contig, distributed across 347 blocks. This is a well known characteristic for genome sequenced *Micromonas* species and other related prasinophytes ^18^, and this chromosomal region is known to experience suppressed recombination and unusual evolutionary dynamics ^19–21^, so we excluded the mating-type region from subsequent genome-wide population genetic analyses. Notably, this region of chromosome 2 was previously found to have few or no introners ^10,20,22^, thus its exclusion is unlikely to affect our introner analyses.

**Figure 2:**
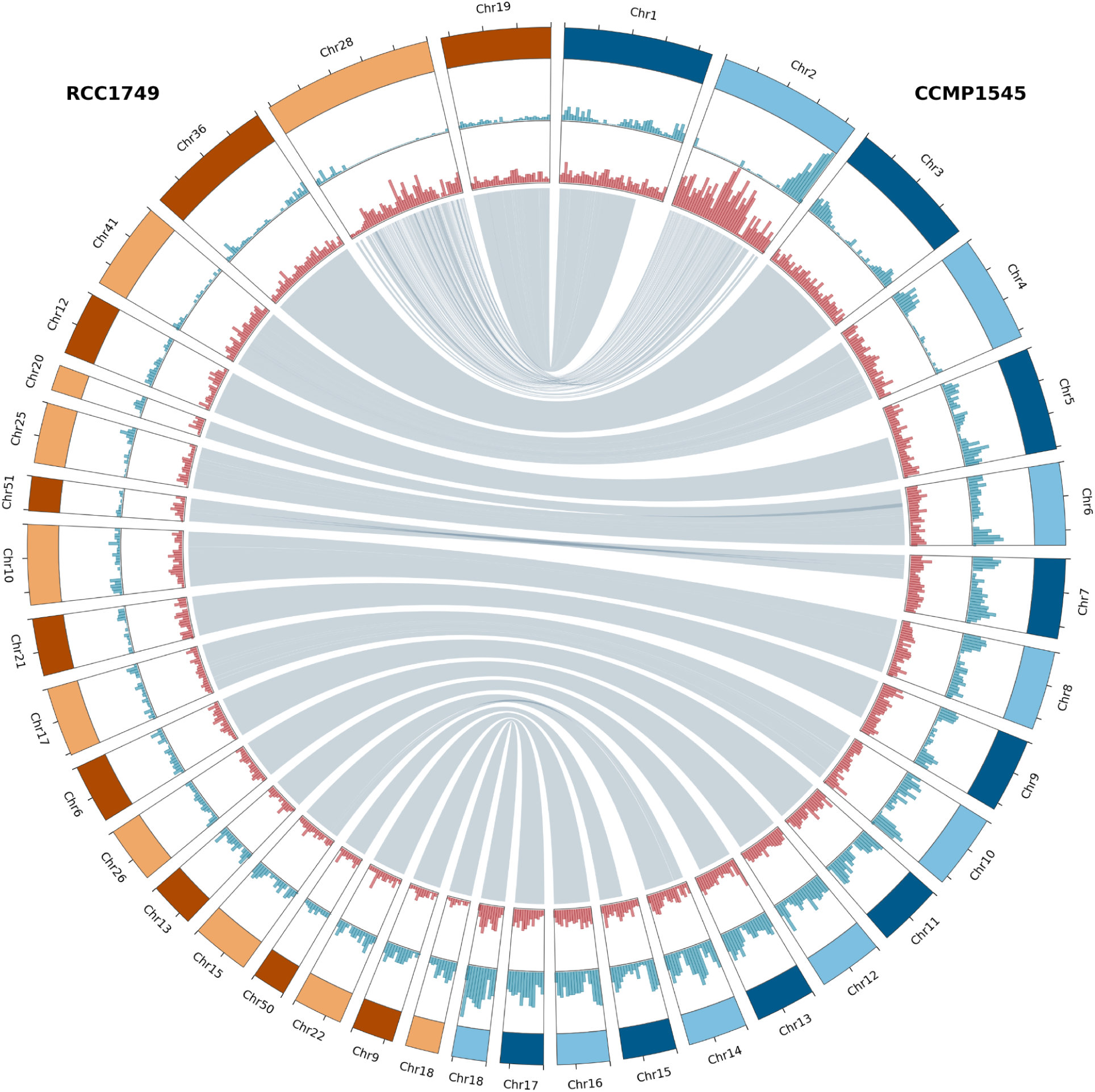
Whole-genome synteny and intron distributions between the CCMP1545 and RCC1749 reference assemblies. Chromosomes from CCMP1545 (blue; right) and RCC1749 (orange; left) are arranged by their principal syntenic relationships. Gray ribbons connect merged MUMmer alignment blocks between assemblies. Histograms show introner counts (cyan, outer track) and canonical intron counts (red, inner track) in 50-kb windows. For visual clarity, Circos plot displays only scaffolds and contigs ≥250 kb, retaining 98.8% of the CCMP1545 input sequence and 96.7% of the RCC1749 input sequence.

### Variation in Introner presence mirrors SNP-level phylogenetic patterns

Introner insertion polymorphism reveals extensive population differentiation between the two *M. pusilla* populations. We developed a custom pipeline to identify orthologous introner insertions using flanking-sequence homology and refined presence/absence calls with read-depth information to construct an introner genotype matrix (Methods). Across all isolates, we identify 6,066 introner insertion sites at confident orthologous sites, of which 4,706 occur in Population 1 and 1,453 occur in Population 2. Remarkably, only 90 introner insertion sites are shared between populations, indicating that the vast majority of introner insertions accumulated after the populations diverged. Population 1 also contains substantial within-population insertion polymorphism, including 619 segregating insertions in addition to 3,421 fixed introner insertions, whereas Population 2 exhibits few detectable polymorphisms possibly due to the limited sample size. Finally, among the 90 shared sites, 64 contain conserved amino acid flanking sequences across both populations, suggesting that they represent ancestral insertions retained across the population split. Of those 64 putative ancestral sites, we identify 44 sites fixed in both populations (Fig. 3a).

**Figure 3:**
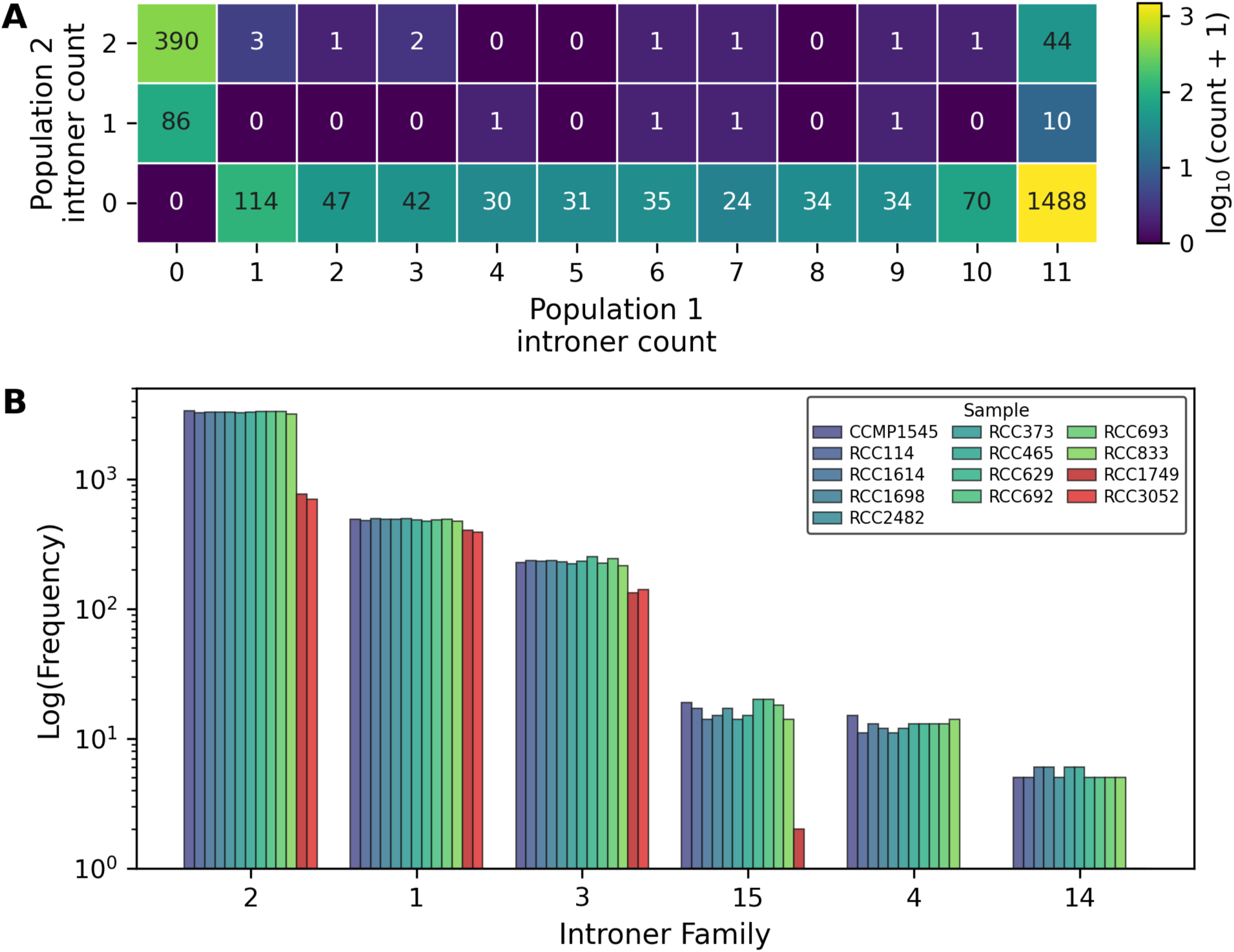
A) Introner allele-frequency spectrum. Joint distribution of introner-present counts across Population 1 and Population 2 for loci that are callable in all isolates. Cell labels indicate the number of loci; color represents log₁₀(count + 1). **B) Introner family distribution.** Numbers of present introners in each sampled strain, grouped according to the introner families defined by Gozashti et al. (2022). Counts are displayed on a logarithmic scale, and colors identify individual strains.

Introners in *M. pusilla* cluster into six distinct families based on sequence composition and length (Fig. 3b, see methods). In Population 1, family 2 is by far the most common, accounting for 80.3% of all introners, while families 1 and 3 are much less common, representing 11.8% and 7.0% of loci, respectively, and families 4, 14, and 15 are rare, accounting for less than 1%. Population 2 shows a distinct family composition. Family 2 is still the most abundant class, but represents a smaller fraction of loci (57.1%), while family 1 is substantially enriched relative to Population 1 (31.1%). Family 3 is also modestly more common (11.6%). Thus, the major difference in introner composition between populations is an enrichment of family 2 in Population 1, and a corresponding enrichment toward family 1 in Population 2, consistent with lineage-specific changes in introner dynamics in the two populations.

We observe an unexpected correspondence between the genomic regions that experienced introner insertion in the two populations. Excluding shared ancestral introners, correlations in introner density are weak at fine scales (Spearman’s ρ = 0.16, p = 1.49 × 10^-102^ in 1 kb windows) but increase steadily with window size, reaching ρ = 0.69 (p = 5.36 × 10^-54^) in 50 kb windows (Fig. S4). Thus, although individual insertion events are largely population-specific, both populations have independently accumulated introners in similar syntenic genomic regions (Fig. 2). Family 2, the dominant introner family in both genome assemblies, shows the strongest large-scale correlation (ρ = 0.55, p = 6.44 × 10^-31^ at 50 kb), whereas families 1 and 3 exhibit weaker but still positive correlations (ρ = 0.26, p = 5.00 × 10⁻⁷ and ρ = 0.28, p = 3.59 × 10⁻⁸, respectively). Together, these results suggest that conserved genomic features, such as chromatin organization or recombination landscape, shape where introners accumulate over evolutionary time.

### Shared introner insertion sites preserve deep population divergence

Introner insertions reside within highly divergent genomic regions between Population 1 and Population 2, reinforcing the observation of limited recent genetic exchange. Divergence is high across every presence class. Population-specific loci carry the most divergent flanks (mean Dxy = 0.145 and 0.171 for Population 1- and Population 2-specific loci, respectively), whereas loci shared between populations are generally less divergent (mean Dxy = 0.117; Mann–Whitney U, p < 0.02 against both population-specific classes) (Fig. 4b). The lower divergence surrounding shared introner insertions suggests that many were transferred between populations by post-divergence gene flow, with inheritance from the common ancestral population likely contributing a smaller share of shared sites. The clearest candidate for the former is a single insertion within *NII1* (ferredoxin-nitrite reductase), a component of the nitrogen assimilation gene cluster, where flanking divergence is approximately four-fold lower than at any other shared insertion (flanking Dxy = 0.009). In contrast, population-specific insertions may have arisen after population divergence, or have been lost from the other population. Thus, the distribution of introner loci across populations largely reflects a record of both ancestral shared variation and subsequent population differentiation.

**Figure 4:**
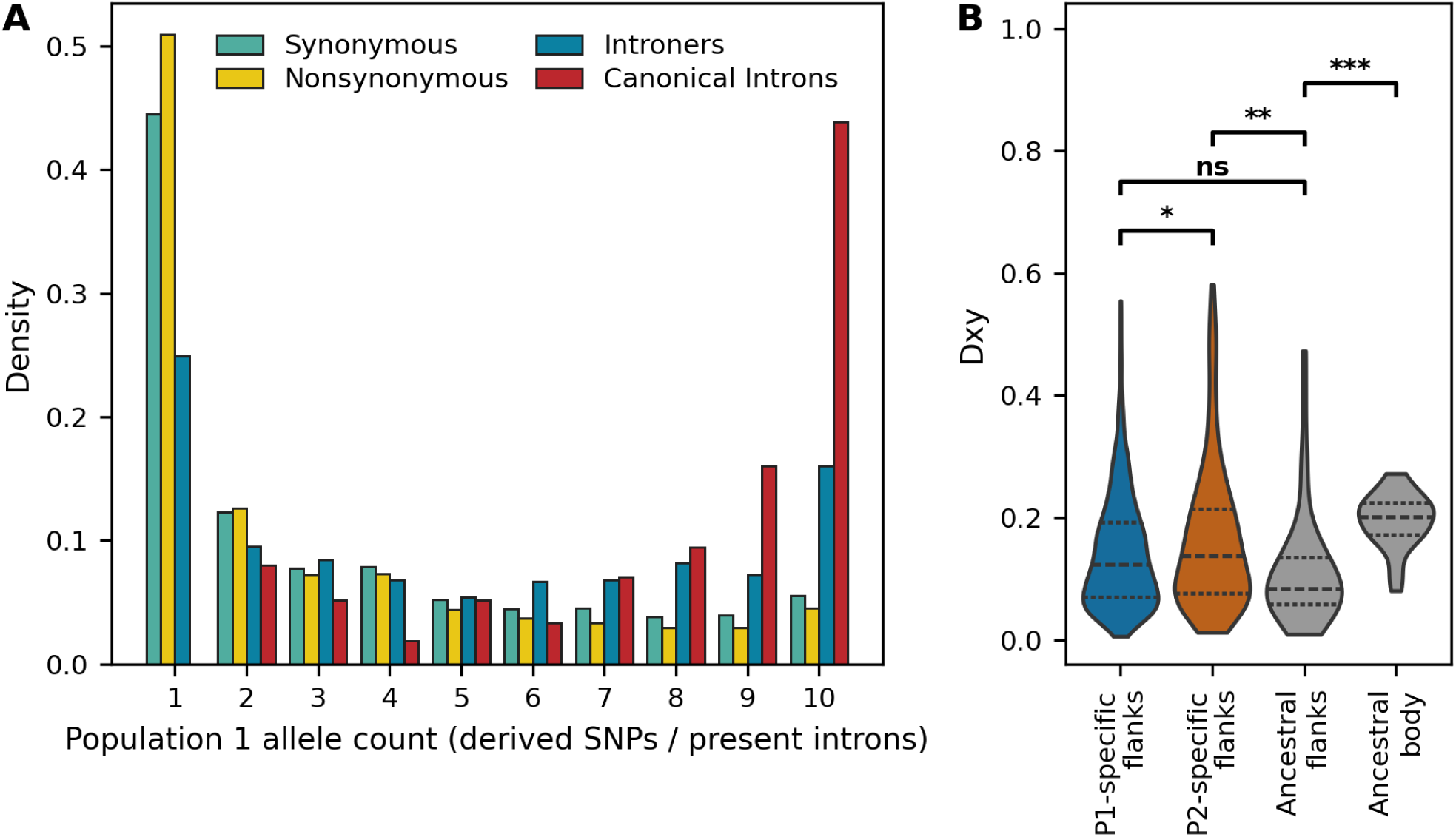
A) Population 1 allele-frequency spectra. Normalized distributions of derived synonymous and nonsynonymous SNPs, introner presence, and canonical intron presence across segregating allele-count classes. SNPs were polarized using Population 2 as the outgroup. **B) Introner locus sequence diversity.** Violin plots show Dxy for population-specific 200bp flanks and ancestral introner flanks and bodies. Horizontal lines indicate quartiles; significance bars show two-sided Mann–Whitney U tests (*(p<0.05), `**`(p<0.01), `***` (p<0.001)).

Introner sequences themselves display much different variation patterns from their surrounding genomic context. Even at ancestral, shared loci, the introner body is more diverged between populations than the genomic flanking regions. Across all callable ancestral loci, mean body Dxy reaches 0.197, nearly double the divergence of their flanking regions (mean flank Dxy = 0.117; p = 6.8 × 10⁻⁸; MWU). This contrast indicates that although ancestral insertion sites have been retained since the population split, introner sequences have evolved substantially faster than their surrounding genomic context (primarily exonic sequence), consistent with weaker evolutionary constraint within the inserted element than the surrounding gene. By comparison, ancestral canonical introns have a mean Dxy of 0.136, closer to flanking-region divergence, suggesting that canonical introns likely experience greater functional or regulatory constraint than introners. Alternatively, introners may evolve rapidly early after insertion and then slow as they age, as reported for newly gained introns in *Daphnia pulex*, which may have evolved faster than synonymous sites ^23^. We do not observe a significantly higher body-to-flank diversity ratio in polymorphic introners than in fixed introners (body/flank diversity ratio 1.82 vs 1.60; p = 0.17; two-sided Wald t-test), however our data may lack insertions young enough to capture an early phase of rapid evolution.

### Population 1 polymorphic introner loci are reflective of both gains and losses

Polymorphic introners within Population 1 display an allele frequency spectrum distinct from that expected under the standard infinite-sites model of sequence evolution. Polarizing presence/absence alleles toward the “absent” state, the introner SFS is strongly U-shaped, enriched for both rare-present and rare-absent alleles, whereas genome-wide synonymous and nonsynonymous SNPs approximately follow the expected L-shaped decline (Fig. 4a). The two tails map onto the two halves of the introner life-cycle such that rare-present alleles are the signature of recent gains not yet risen in frequency, while rare-absent alleles (near-fixed for presence) are consistent with introners that have been lost subsequent to their initial fixation. This spectrum is therefore consistent with a dynamic process of recurrent introner gain and loss, rather than the accumulation of variants under a mutation process dominated by forward mutation with negligible back mutation.

Sequence diversity within introner bodies independently supports this gain-and-loss interpretation of the site-frequency spectrum. If rare-present alleles largely represent recent gains, their introner bodies should exhibit less diversity because less time has elapsed for variation to accumulate following insertion. Consistent with this expectation, polymorphic Population 1 introners have lower median π than fixed introners (0.0015 versus 0.0034; p = 4.9 × 10⁻^16^; MWU) and fewer segregating sites per callable base (median 0 versus 0.0116; p = 1.2 × 10^-85^; Fig. S2). Putative loss loci (introners absent in two or three strains) also show a suggestive but nonsignificant trend toward a stronger local reduction in flanking sequence diversity than matched fixed introner loci evaluated in the same strains (near/far π ratio 0.71 at putative loss loci vs. 0.95 at fixed loci; p = 0.16; two-sided Wald t-test). Overall, these patterns are consistent with recent insertions comprising a substantial fraction of polymorphic introners.

A molecular evolution model fit to the presence/absence spectrum supports the conclusion that segregating introner polymorphism has been shaped by both recurrent gain and loss. We fit a gain/loss mixture model to the full Population 1 introner SFS, conditioned on the demographic history inferred from 4D sites, so that the fitted rates are corrected for the population’s expansion history (see methods). Under the best-fitting 4D-site demographic model, the introner SFS was best explained by both gain and loss components, where gain outpaced loss (per-locus scaled effective rates 0.035 vs. 0.023), and the model resolved the U-shape into its two origins. In this model, rare-present alleles are overwhelmingly inferred to be gains (P(gain) = 0.96 for present-allele doubletons), while high-presence alleles are predominantly inferred to be losses(P(loss) = 0.73 for absent-allele doubletons). These results demonstrate that the introner SFS arises from the joint action of recurrent gain and loss processes operating on a dynamically changing set of insertion loci.

Applying the same gain/loss model to canonical (non-introner) introns shows that the U-shaped spectrum is a specific feature of introners, suggesting that unique evolutionary processes are acting on introners. In this class of presumably ancestral introns, the gain component is effectively absent (θ_gain ≈ 0), indicating that detectable intron acquisition does not contribute measurably to their frequency spectrum over this evolutionary timescale. In contrast, the normalized per-locus loss parameter is significantly higher for introners than for canonical introns (0.0265 versus 0.0143; likelihood-ratio test, χ² = 40.58, p = 1.9 × 10^-10^). Thus, recurrent gain is accompanied by an elevated loss component in introners, potentially reflecting selection against deleterious insertions or weaker selective constraints against their loss relative to established introns.

After accounting for the relative numbers of loci subject to gain and loss, the aggregate rate of introner acquisition (θ_gain = 202.7) is broadly comparable to the aggregate rate of introner loss (θ_loss = 131.1). Canonical introns demonstrate a similar overall loss rate (θ_loss_canonical = 62.2; per-locus = 0.014), and we note that the sum of canonical intron and introner loss rates (θ_loss_overall = 193.3) is quite similar to the rate of introner gain. This balance suggests that Population 1 introns may be maintained near a short-term dynamic equilibrium, where recurrent gains replenish insertions removed by ongoing loss. However, the pronounced differences in overall introner content between populations 1 and 2 indicates that longer-term dynamics are not close to an equilibrium despite the presence of the same introner families. Furthermore, short-term stability in total introner abundance does not imply stability in intron composition. Continued turnover of individual loci will gradually replace ancestral canonical introns, which are subject primarily to loss, with introner-derived sequences, progressively reshaping the genomic intron repertoire even in the absence of net intron expansion.

### Introner turnover is associated with recombination but not with other signatures of reverse-transcription-mediated intron loss

Introners are associated with higher recombination rates. We used pyrho ^24^ to estimate a recombination landscape for *M. pusilla* using polymorphic SNPs (see methods). Fixed introners in Population 1 are positively correlated with increasing recombination rates (42.4% elevated; p = 0.001; MWU), and polymorphic introners are even more strongly associated with elevated local recombination rates (94.5% elevated; p = 6.89 × 10^-6^; MWU; Fig. S3). Polymorphic canonical introns are also associated with elevated recombination rates (79.7% higher; p = 0.010; MWU), indicating that the strong association between polymorphism and recombination is not unique to introners and suggesting a similar mechanism causes intron loss for both. In Population 2, all introners show a similar but weaker and nonsignificant elevation relative to a population-specific exonic background (13.0%; p = 0.092; MWU). The excess in polymorphic introners relative to fixations likely partially reflects more ancient coalescence in highly recombining regions due to the attenuated effect of linked selection ^25–27^, as SNPs are also similarly enriched compared to monomorphic 4D sites (22.4% elevated; p = 1.91 x 10^-78^; MWU). The elevated recombination rates observed for fixations and polymorphisms may indicate that recombination enhances the rate of insertion of new introner elements, and may explain the absence of introners from the non-recombining mating-type region (reported previously in ^10^).

Additional features of a reverse-transcription-mediated introner loss model are largely unsupported by the data. Recent-loss introners show no enrichment toward gene 3’ ends, as predicted by reverse-transcriptase-mediated intron loss (p = 0.422; MWU)^28^, and canonical intron losses showed a similar pattern (p = 0.368; MWU). Using RNA-seq-supported splice junctions, we classified each junction as GT-AG or GC-AG based on the donor and acceptor dinucleotides in the assembly. The proportion of junctions using canonical GT-AG sites did not differ between fixed and polymorphic introners (78.8% vs. 76.4%; p = 0.404; CMH test stratified by introner family), nor did the proportion using GC-AG sites (p = 0.385; CMH test). Fixed and polymorphic introners occurred in genes with similar expression (permutation p = 0.219 - 0.923; CMH test), with only a modest difference in introner length (median 170 vs. 174 bp; permutation p = 0.0002).

Together with the comparable per-locus loss rates inferred for introners and canonical introns, these results argue against a simple, transcript-mediated model in which reverse-transcriptase processivity is the primary determinant of intron loss. The relatively short genes of *M. pusilla* may also reduce the importance of incomplete reverse transcription as a source of positional bias, since even incomplete transcripts may frequently span much of a gene. Alternatively, if recombination is the primary rate-limiting step in cDNA-mediated intron loss, as might be expected in a species that reproduces predominantly through mitotic division where recombination may be relatively rare, local recombination rates could influence the probability of successful intron loss as the primary step without producing a strong 3′ positional bias or association with gene expression.

### Little Evidence that Positive Selection Plays a Role in Shaping Introner Distributions

We found little evidence that introner turnover is strongly affected by recent positive selection. Adaptive transposable-element insertions can be accompanied by selective-sweep signatures in linked sequence ^29^, motivating a test of introner overlap with candidate sweep regions. Fixed and polymorphic introners were not enriched in candidate selective-sweep regions identified with SweepFinder2 (0.43% overlap versus 0.94% expected by permutation; p = 0.210), suggesting that recent selective sweeps are not a major determinant of their genomic distribution.

### Introner Presence Affects both Transcript Isoform Diversity and Expression

Within genes, differences in introner polymorphism are associated with corresponding differences in transcript isoform diversity. Using long-read R2C2 sequencing across three *M. pusilla* strains (CCMP1545 and RCC1614 from Population 1 and RCC1749 from Population 2), we quantified transcript isoforms and modeled introner number within orthologous genes while accounting for strain and sequencing depth. A gene-conditioned Poisson model found that one additional introner was associated with 24.0% more alternative isoforms on average beyond the baseline transcript (RR = 1.24, p = 5.7 × 10⁻⁵; Fig. 5a; Fig. 6). Thus, within-gene differences across strains support a positive association between introner number and isoform richness.

**Figure 5:**
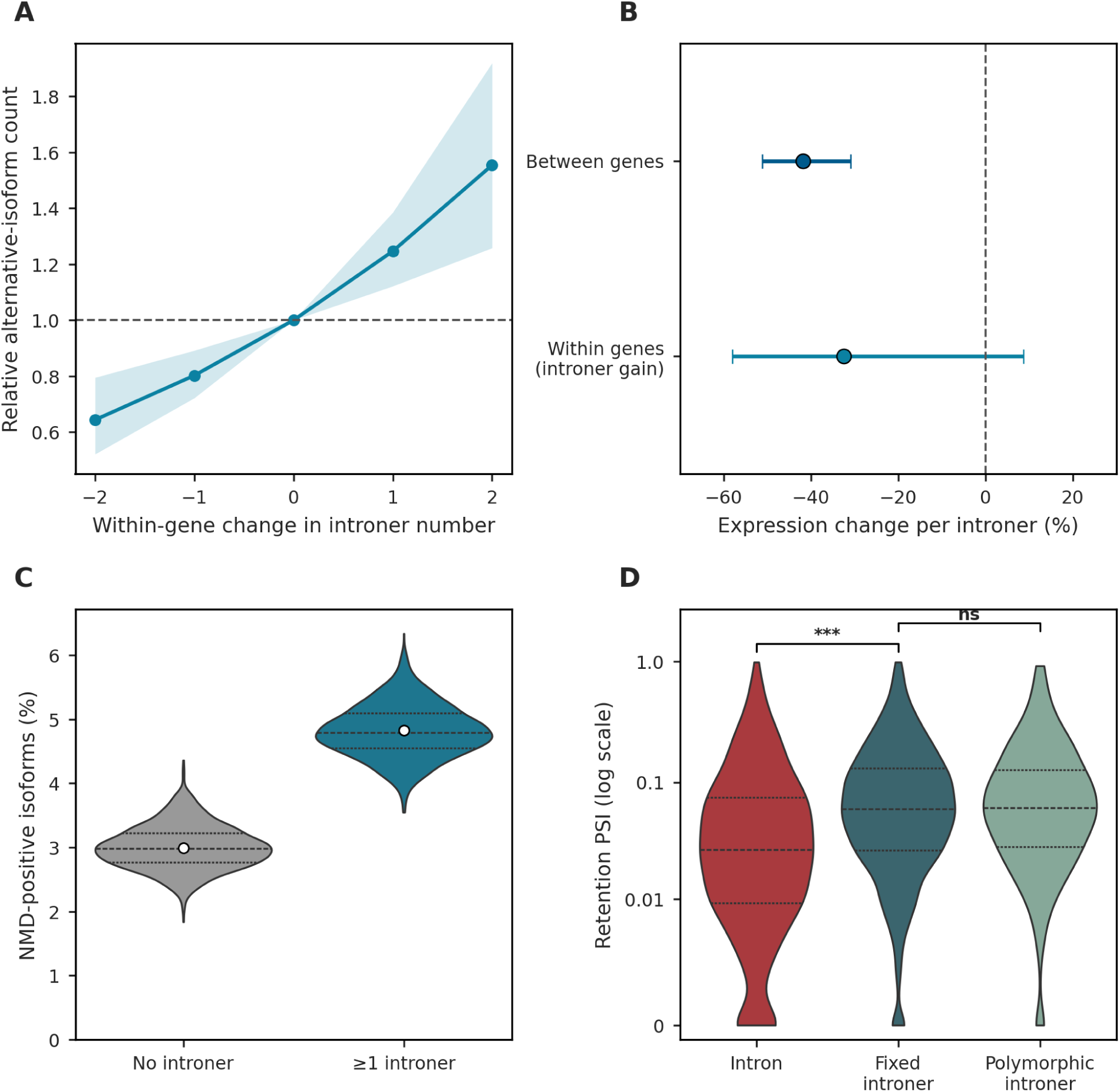
Functional associations of introners with transcript processing and gene expression. (A) Predicted relative alternative-isoform count as a function of within-gene changes in introner number; shading indicates the 95% confidence interval. (B) Model estimates of RNA-seq expression differences associated with introner number and gains relative to CCMP1545. (C) Observed percentage of predicted NMD-targeted multi-exon isoforms in genes without versus with at least one introner. White points show the pooled observed percentages; violins show the gene-cluster bootstrap distributions (1,500 replicates), with dashed and dotted horizontal lines marking the bootstrap median and interquartile range. (D) Intron-retention PSI distributions for conventional introns as well as fixed or polymorphic introners. Higher PSI indicates lower splicing efficiency; internal lines show quartiles. Polymorphic and fixed introners did not differ significantly in retention PSI. Brackets show two-sided Mann–Whitney U tests with P values: (***, *P* < 0.001; ns, *P* ≥ 0.05).

**Figure 6:**
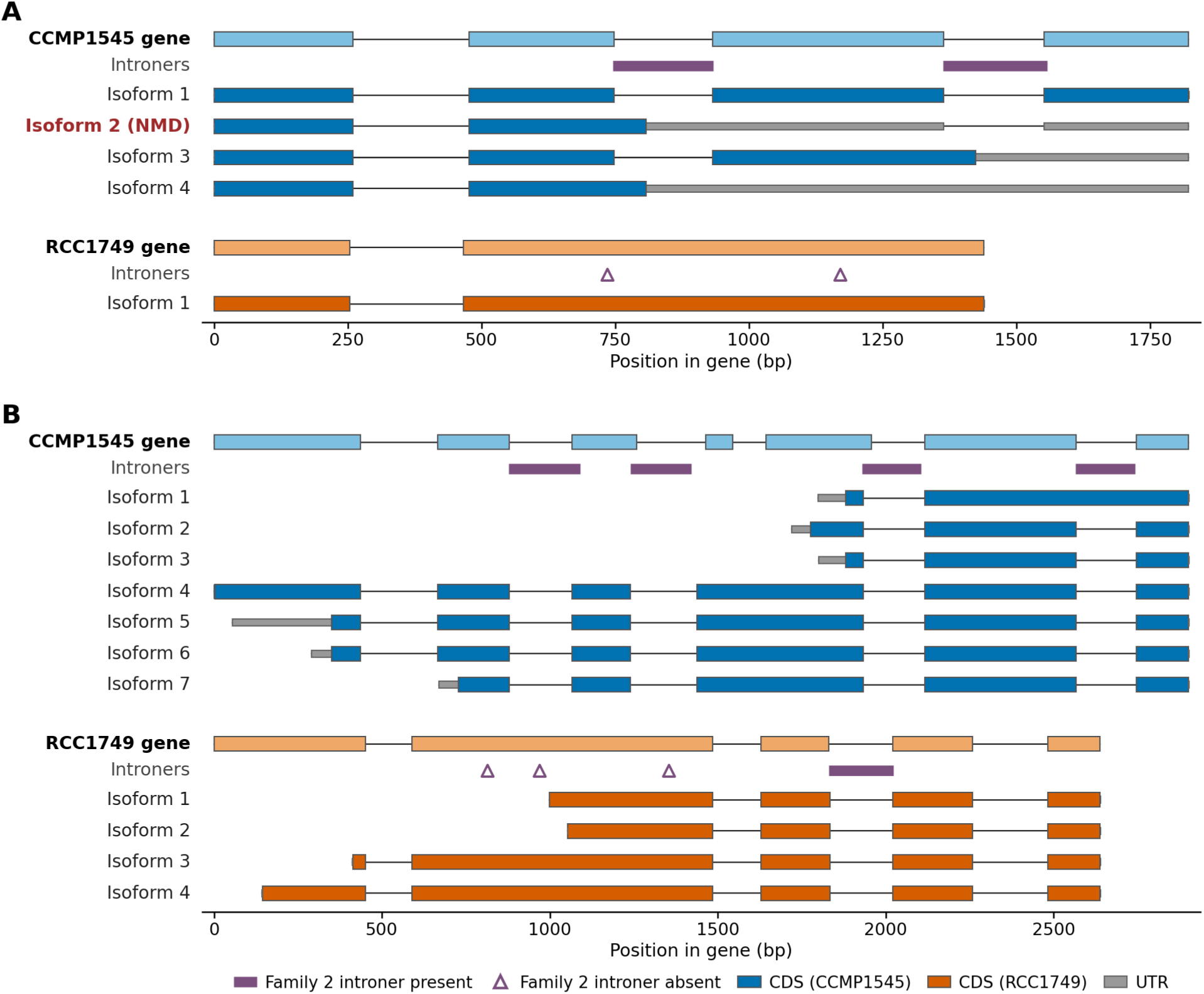
Introner polymorphism and transcript isoform diversity at two representative genes. Panel A and B genes are MicpuC2.EuGene.0000010132.3.0.228 and MicpuC2.estExt_Genewise1.C_100540.3.0.228, respectively. Reference gene models and high-confidence R2C2 transcript isoforms are shown for CCMP1545 and RCC1749. Coding regions are colored by strain (CCMP1545 blue, RCC1749 orange), untranslated regions are grey bars, and introns are represented by thin connecting lines. Plum bars mark present introners, whereas triangles represent absent introner loci in RCC1749.

Genes carrying more introners are associated with lower expression (Fig. 5b). Using a negative binomial GEE that isolates between-gene variation in introner number and accounts for strain, GC content, and sequencing depth, we find that each additional introner is associated with 42% lower gene expression (RR 0.58, 95% CI 0.49-0.69, P=9 x 10^-10^). Using a gene fixed-effect Poisson model, we compared orthologous alleles that differ in introner presence and find that introner-present alleles tend to be expressed 32% lower, though this effect was not statistically significant (RR 0.68, 95% CI 0.42-1.09, p = 0.11). Together, these results indicate that introners are concentrated among genes with relatively low expression. Introner-present alleles contribute a consistent but non-significant trend toward lower expression, which leaves open a contribution of introner acquisition to reduce gene expression, in addition to the clear tendency of introners to occur in lowly expressed genes. Although this analysis cannot prove causality or exclude the possibility that introners preferentially insert into genes that already contain alleles that downregulate expression, the observed pattern may indicate that introner insertion itself may reduce effective gene expression.

We also find that polymorphic introners splice as efficiently as fixed introners, indicating both that they are broadly compatible with host splicing and that a baseline level of splicing efficiency is likely required for their persistence in the population. After accounting for gene expression and replicate effects using a beta-binomial model, we find that polymorphic and fixed-present introners have nearly identical retention rates (0.122 and 0.118, respectively; marginal-contrast p = 0.39). Canonical introns have a lower retention rate (0.08, p = 0.015), suggesting greater apparent splicing efficiency than either introner class (Fig. 5d). Thus, although introners overall may splice somewhat less efficiently than canonical introns, we find no evidence that polymorphic introners impose a greater splicing-associated burden than fixed introners, arguing against inefficient splicing and consequent purifying selection as an explanation for their segregating frequencies in Population 1. Introners as a class may nonetheless impose a modest, shared cost on their host genes, where higher retention diverts a fraction of transcripts away from correct splicing.

Introner-containing genes are enriched for isoforms that contain premature stop codons and are expected to be targeted by nonsense-mediated decay ^30^, offering a route by which introners could depress host expression. *M. pusilla* maintains an unusually balanced transcriptome in which 70.1% of multi-isoform genes show high Shannon evenness (J′ > 0.7; median, 0.82), with secondary isoforms often maintained near the abundance of the primary transcript ^20^. Isoform diversity scales with isoform count (r = 0.72), so introner-associated isoform gains translate directly into greater transcript diversity. A fraction of that diversity is non-productive, where 3.7% of multi-exon isoforms were predicted NMD substrates. In a binomial GLM clustered by gene, isoforms from introner-containing genes had 2.44-fold higher odds of containing a premature termination codon, consistent with potential NMD targeting (95% CI, 1.61–3.70; p = 2.4 × 10^-5^) (Fig. 5c). At the level of individual loci, retention of an introner in full-length R2C2 transcripts would introduce a PTC in 92% of cases, so mis-processed introner transcripts are almost always non-productive. Introners are therefore associated not only with greater isoform diversity but also with a larger proportion of transcripts predicted to undergo NMD, providing a potential mechanistic link between introner presence and lower effective gene expression. We further emphasize that because NMD acts on transcripts before they contribute to the sequenced RNA pool, our transcriptomic data capture only the surviving fraction of these aberrant transcripts, and the observed increase in missplicing and reduction in expression may therefore underestimate the magnitude of introner-associated transcriptional disruption.

### Introners Display Significant Gene Enrichment and Depletion Patterns

Introner-containing genes are depleted for core ribosomal and transcription-associated functions. GO enrichment analyses of introner-containing genes, evaluated against a CDS-length-weighted permutation null (see methods), reveals strong and consistent depletion of ribosomal subunits and structural constituents, ribonucleoprotein complexes, DNA-templated transcription, transcription regulator activity, and RNA polymerase II-associated terms (empirical FDR < 0.001). This depletion is observed across the full introner set and independently among Population 1-fixed, Population 2-fixed, and family-2 introners, indicating that the functional bias is shared across lineages and introner classes (Fig. 7; Table S4). Together with the observed association between polymorphic introner gains and reduced gene expression, these patterns support a model in which introners are preferentially retained in genes where modest reductions in expression are tolerated or even beneficial, while being selectively eliminated in genes requiring tightly constrained transcriptional output.

**Figure 7:**
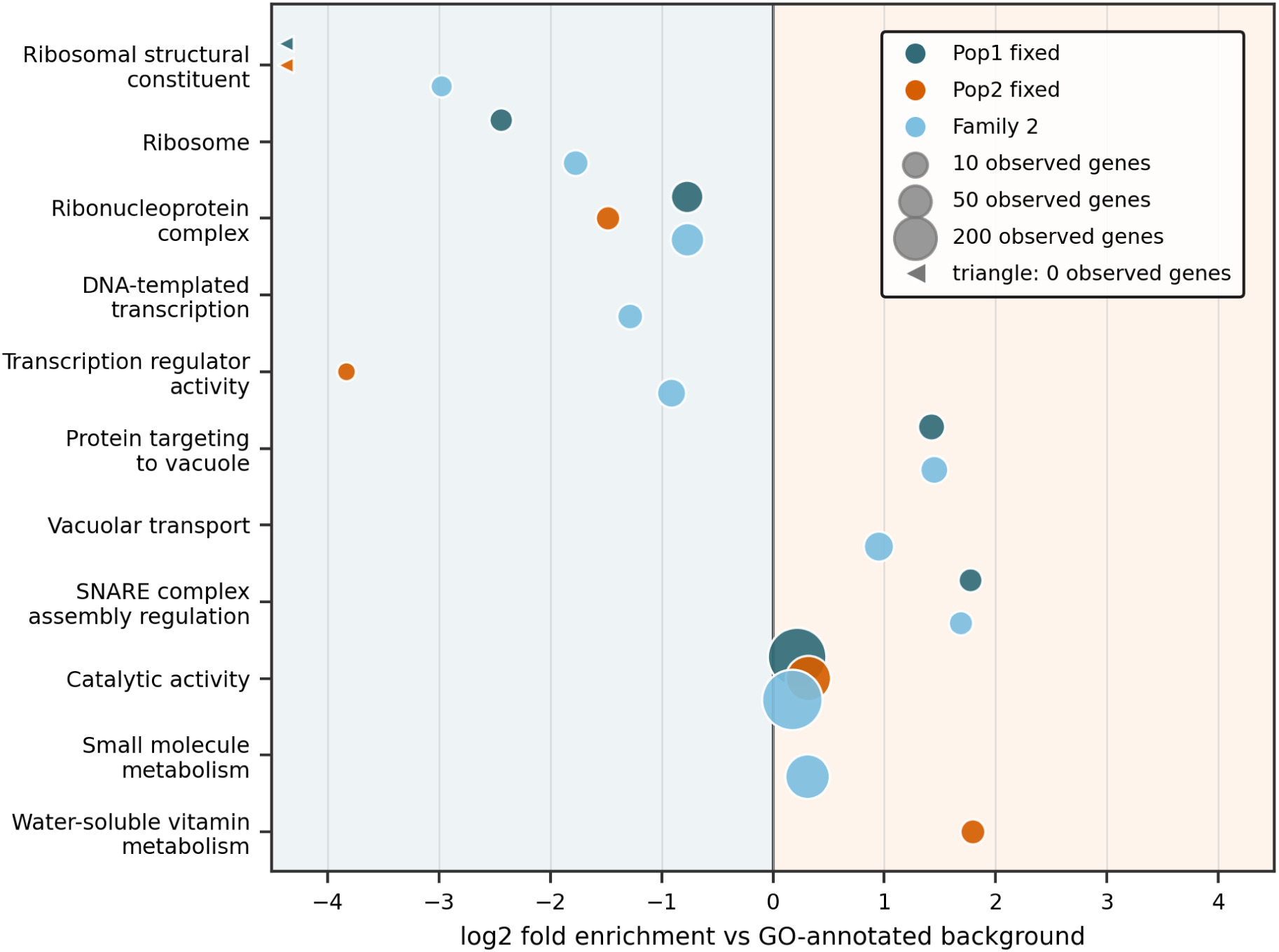
Gene Ontology enrichment among introner-associated gene groups. Representative GO terms are shown for genes containing Population 1 fixed introners, Population 2 fixed introners, or Family 2 introners. The x-axis gives log₂ fold enrichment relative to the GO-annotated background; positive and negative values indicate enrichment and depletion, respectively. Point area scales with the number of observed genes, while triangles denote terms with no observed genes.

Functional enrichment among introner-containing genes differs markedly between introner families. Introner-containing genes are enriched for catalytic and oxidoreductase activity, small-molecule metabolism, vacuolar transport, and protein localization to the vacuole (Fig. 7; Table S4). Much of this signal is family-specific however, where family-1 introners are enriched in cytokinesis, cell septum assembly, Ras signaling, and mitotic-exit regulation terms, whereas family-2 introners are enriched in SNARE-complex assembly and vesicle-mediated transport. These distinct functional associations suggest that the genomic distribution of introners is not governed by a single accumulation process, but instead reflects the independent evolutionary histories of individual introner families.

Population-specific introner distributions may contribute to ecological differentiation by disproportionately affecting genes involved in vitamin-dependent and redox metabolism. Genes containing introners fixed in both Population 2 isolates are enriched for water-soluble vitamin metabolism, including genes associated with thiamine, riboflavin, biotin, and ascorbate pathways (3.47-fold enrichment; p = 7.87 × 10^-5^; Fig. 7; Table S4). Because these compounds function as cofactors or redox metabolites in central metabolism, this enrichment raises the possibility that introner turnover has contributed to population differences in the regulation or plasticity of cofactor-dependent metabolism ^28,31^. Such differences could influence responses to environmental vitamin availability, microbial metabolite exchange, or light- and oxidative-stress regimes. However, we caution that introner presence does not itself demonstrate altered gene function, and the small number of Population 2 isolates make this an ecological hypothesis rather than evidence of adaptive differentiation.

## Conclusion

Our results show that introner evolution in *M. pusilla* is a dynamic process of recurrent gain and loss operating over population-level timescales. The two deeply diverged populations differ about fourfold in introner abundance and share few orthologous insertion sites, indicating extensive lineage-specific turnover. Within Population 1, the introner allele-frequency spectrum and demographic modeling show that this turnover is ongoing, with recurrent gains balanced by losses that resemble those of canonical introns. Polymorphic introners are concentrated in regions of elevated recombination, and both populations accumulate introners in similar broad genomic regions despite almost no overlap in individual insertion sites. Introner landscapes can therefore change rapidly within a species while remaining shaped by conserved features of genome architecture.

Introner insertion also has direct consequences for gene regulation. Within orthologous genes, each additional introner was associated with 24% more observed alternative isoforms and introner-containing genes produced a larger share of isoforms predicted to undergo nonsense-mediated decay (NMD). Together, these findings suggest a mechanism by which introners can lower functional gene expression. Each insertion creates new opportunities for alternative splicing, and a fraction of the resulting isoforms are non-productive and degraded by NMD or other pathways. Because introners can insert at hundreds to thousands of loci, this mechanism could reduce functional expression at many genes at once, and on short evolutionary timescales. Introners may thus provide a mode of regulatory change beyond the insertion of promoters or enhancers, one that operates through the splicing and surveillance machinery and could reshape genome-wide expression patterns far faster than gradual accumulation of point mutations. The depletion of introners from ribosomal and transcription-associated genes is consistent with purifying selection removing insertions where tightly constrained expression is required, while genes tolerant of modest downregulation may retain them.

Our results also inform the ongoing debate about parallel gain. Introns are found at corresponding positions in deeply-diverged eukaryotes ^32,33^. The parsimonious inference is that many introns are ancient, however some have suggested that many shared intron positions reflect parallel intron insertion ^34^. Here, we find that closely-related introners acting in closely-related species show little parallel gain, casting doubt on the notion that introns created independently in deeply-diverged eukaryotes separated by considerable coding sequence change frequently insert into corresponding positions.

More broadly, introners function as a repeated source of new spliceosomal introns whose fate is set by genomic context and by the molecular costs they impose on their hosts. By capturing gain, persistence, and loss within a single species, *M. pusilla* shows that introner-derived introns are not static remnants of ancient expansions but a continually changing component of the genome. This framework may help explain how episodic introner activity can produce both rapid intron turnover within populations and the large differences in intron content seen across eukaryotes.

## Methods

### Culturing of *M. pusilla*

To acquire DNA, we used in-house cultures, or obtained cultures or DNA from the Roscoff Culture Collection. Sequencing revealed that CCMP490, RCC647 and RCC835 had near-identical genotypes to RCC144, RCC693 and CCMP1545, respectively. We therefore excluded the former three isolates, retaining thirteen isolates in the final dataset. Isolate RCC834 used in RNA-seq analysis is a redeposition of the same strain (PL27) in two culture collections, CCMP1545 from the NCMA, USA and RCC834 in the RCC, FR. CCMP1545 is the *M. pusilla* type strain initially sequenced by Worden et al. ^10^ and widely used as a reference genome for this species. The full list of strains and metadata can be found in Table S1.

We previously reported RNAseq data for CCMP1545 in ^20^. We describe the data production here for completeness, but note that reanalysis of those data should consult our first report. All other genomic and RNA-seq data produced is novel to this work.

For RNA analysis we grew three *M. pusilla* isolates, CCMP1545, RCC1749 and RCC1614 in 0.8X salinity artificial seawater with L1 supplements (without Na_2_SiO_3_), ^35^ using the L1 kit purchased from the National Center for Marine Algae/Bigelow (cat. No. MKL150L). We maintained 10ml cultures in vented T25 flasks at 18°C under a 14h light:10 h dark illumination cycle at 14 microEinsteins (uE), and scaled these cultures up as needed for DNA preparation. Genomic DNA (>50 kb) for Illumina sequencing was prepared according to the protocol posted at https://www.mbari.org/wp-content/uploads/2015/11/CTAB-DNA-Extract_GenomeSeq-quality.pdf.

To obtain high molecular weight DNA for nanopore sequencing of RCC1749 isolate the above protocol was modified as follows. After addition of isopropanol for DNA precipitation, the DNA was gently spooled onto a glass capillary tube. The capillary tube with the gently wrapped DNA precipitate was rinsed through two changes of 70% ethanol for 30 min each and then without drying, was placed in 400 ul TE at 4°C for 3-5 days until the DNA was uniformly resolubilized. This DNA was sampled only with wide bore pipette tips, and was never subjected to centrifugation or vortexing.

### RCC1749 long read assembly and alignment with CCMP1545

We constructed a long-read assembly of RCC1749 using Oxford Nanopore sequencing. Raw reads were quality-filtered to retain only sequences ≥5,000 bp in length, totaling approximately 5.38 Gb and ∼244× estimated genome coverage assuming a 22-Mb genome. We performed *de novo* assembly using Flye v2.9.1 ^36^ with the --nano-hq parameter, a 22-Mb expected genome size, and target assembly coverage of 50×. The resulting draft assembly was polished through a three-step process: first with Racon ^37^ using nanopore read alignments generated by BWA-MEM ^38^, followed by consensus calling with Medaka (https://github.com/nanoporetech/medaka), and final polishing with Homopolish ^39^ using the R9.4.pkl model. The RCC1749 assembly comprised 26 contigs > 10 kb length, with 4 contigs containing telomeres at both ends, 14 contigs with telomeres at one end, and 8 contigs with no telomeric sequence. Assembly completeness and quality were assessed using BUSCO ^40^ and QUAST ^41^, respectively.

We used MUMmer v4.0 ^42^ to perform a whole-genome number alignment between the CCMP1545 v3.0 assembly and RCC1749 *de novo* assembly. Alignments were filtered with delta-filter -1 to retain one-to-one matches. The filtered alignment contained 11,027 alignment blocks spanning 15.79 Mb of CCMP1545 and 15.85 Mb of RCC1749, corresponding to 71.9% and 81.5% of the respective assemblies. Aligned regions had a length-weighted mean nucleotide identity of 90.9%. Alignment blocks had a median length of 667 bp and a maximum length of 54.2 kb.

### RNA extraction and cDNA library preparation for isolates RCC834, RCC1614 and RCC1749

We extracted RNA in four replicates from approximately 1E8 cells of *M. pusilla* strains RCC834, RCC1614 and RCC1749 using a mixture of 750uL Trizol and 250uL chloroform, followed by purification with a Qiagen RNeasy extraction kit. We prepared cDNA libraries through two sequential reactions. First, we performed reverse transcription on 200 ng of total RNA using Smartscribe reverse transcriptase, FS buffer, DTT, indexed oligo-dT primers, and a template switching oligo (TSO), incubating at 72°C for 3 minutes and 42°C for 60 minutes. Next, we amplified the resulting cDNA by PCR using KAPA HotStart master mix with primers targeting the oligo-dT and TSO sequences. All oligo and primer sequences can be found in Table S5.

### Illumina sequencing

We prepared Illumina paired-end libraries from the *M. pusilla* isolates using genomic DNA or RNA-derived cDNA libraries using a Tn5 transposase-based protocol ^43^ followed by selection for fragments >= 300 bp with a Zymo Select-a-Size DNA Clean & Concentrator kit for each sample. We sequenced both genomic DNA and cDNA libraries using Illumina NextSeq paired-end sequencing with a 150bp read length. Libraries covered an average read depth of 204x per isolate for genomic DNA, and an average 35.8 million read pairs per replicate for cDNA libraries.

### RNA-seq analysis

RNA-seq reads were aligned to strain-specific reference genomes using HISAT2 v2 ^44^. Resulting alignments were sorted and indexed using samtools. Gene expression quantification was performed using featureCounts from the Subread package, counting paired-end reads at the exon level and grouping by gene_id.

### *M. pusilla* variant calling

We performed variant calling against both CCMP1545 and RCC1749 assemblies to generate accurate haplotypes for the 12 non-reference *M. pusilla* strains. First, alignment files for each strain were preprocessed, where reads with TP:Z tags were removed using awk, and files were processed with Picard AddOrReplaceGroups to add standardized read group information. Duplicated reads were subsequently identified and marked using GATK MarkDuplicates ^45^.

Variant discovery was performed using a two-pronged approach. SNPs and small indels were called for each strain using GATK HaplotypeCaller. In parallel, large, non-reference insertions (>40bp) were identified and assembled *de novo* from each alignment file using INSurVeyor ^46^. The variant calls from GATK and large insertions from INSurVeyor were then merged into a comprehensive, non-redundant variant set using bcftools isec and bcftools concat ^47^. The final Variant Call Format (VCF) file was filtered to retain only high-quality variants (QUAL > 30) using GATK VariantFiltration. Finally, the filtered variants were applied to the corresponding reference genome using GATK FastaAlternateReferenceMaker to produce a final haplotype FASTA file for each strain against each of the two references.

### Pangenome construction

We constructed a pangenome from 13 reference and strain-specific local *de novo* assemblies using minigraph-Cactus ^15^, designating CCMP1545 and RCC1749 as reference genomes. The workflow partitioned the initial minigraph alignment into scaffold-level subproblems, performed progressive Cactus alignments for each partition, and combined the alignments into a whole-genome HAL representation. The resulting graph contained 25.36 Mb of sequence distributed across 3,363,118 nodes and 4,578,075 edges. Both a VCF containing the graph variants and the deconstructed graph assemblies were used for downstream analysis.

### Strain-specific protein encoding gene annotation liftover

We extracted protein sequences from the CCMP1545 reference assembly using its corresponding v3.0 gene annotations and aligned them to each sample-specific assembly using miniprot ^43,48^ with protein-to-genome alignment and GTF output enabled. When a reference protein aligned to multiple candidate loci, the nucleotide sequence of each candidate interval was extracted and compared with the corresponding concatenated CCMP1545 CDS using splice-aware minimap2 alignments ^49^. We then resolved protein mapping globally to retain one locus per reference protein and prevent the same locus from being assigned to multiple proteins. Resolved mappings were required to have at least 70% sequence identity based on the miniprot PAF alignment, and when retained gene models overlapped on the same target contig, the model with lower sequence identity was removed.

### Seed introner discovery

We identified and catalogued introner sequences from multiple sources of genomic evidence. We first curated a high-confidence “seed” database of introners from known introns previously identified via RNA-Seq analysis for both reference genomes. To create a non-redundant set, any overlapping intron annotations were resolved by retaining only the longest sequence. This curated set was then subjected to an all-vs-all BLASTn search to identify families of related sequences. Only sequences that shared homology with another sequence in the set (>= 80% identity over >=80% of both query and subject length) were retained, forming our reference introner database. We used this seed introner set to identify additional homologous sequences from insertion variants derived from our Cactus graph. Each of these sequence sets was searched against our reference introner database using BLASTn. Sequences from these datasets that exhibited high homology to the reference introners (>=80% identity over >=80% length) were classified as introners.

### *M. pusilla* Introner Genotyping

Using our high-confidence introner reference set, we identified candidate loci in each assembly and constructed a genotype matrix spanning all orthologous loci. We searched each assembly with BLASTn using reference introners as queries, retaining hits with ≥80% nucleotide identity and alignment lengths 80–120% of query length. Hits at identical or overlapping target coordinates were collapsed by favoring longer queries and then higher identity, and low-complexity candidates were removed. Candidate bodies were then compared by BLASTn with individual *M. pusilla* introners from the families described by ^13^. The highest-bitscore hit determined family assignment, and candidates required ≥70% identity and ≥80% query coverage. Genic candidates additionally required a GT or GC 5′ splice donor within the first 20 bp; candidates spanning gene boundaries were excluded.

We next compared loci among assemblies using the 100-bp sequences immediately flanking each validated candidate. Left and right flanks from every query strain were aligned separately to every other assembly with BWA-MEM ^38^. In the primary pass, retained flank alignments required MAPQ ≥30 and at least 70 aligned bases, with both flanks mapping to the same target contig. A target locus was called present when the mapped interval overlapped a validated introner by at least 60% of the shorter interval; concordantly mapped flanks without a validated introner were called absent, including intervals with a gap <40 bp or total span <200 bp. Loci with an unmapped flank, flanks mapping to different contigs, or an implausibly long forward-strand span (>500 bp) were called missing. Unresolved comparisons between populations were re-evaluated using relaxed BWA-MEM thresholds and searches guided by conserved host-gene and neighboring-gene context.

Pairwise relationships between orthologous loci were represented as a network of connected components in which nodes corresponded to sample-specific genomic loci and edges represented supported present–present or present–absent relationships. Ortholog groups were then iteratively refined using gene-relative insertion fingerprints, codon position, flanking amino-acid context, and tandem-duplication evidence, followed by introner-body sequence comparisons to assess within- and between-population orthology. Samples that failed to produce alignments for loci were encoded as missing data. Finally, we verified each locus assignment using short-read depth across each locus, requiring that loci have both junction-spanning reads and greater than 10x coverage.

### Population-wide SNP Analysis

We used the VCF file derived from the Cactus graph and filtered out all indels and identified 4-fold degenerate (4D) sites using degenotate. We performed PCA on the 4D sites using PLINK ^50,51^ with window size 50, step 5, and r² threshold 0.2, with analysis restricted to LD-pruned SNPs to reduce correlation effects. We then identified synonymous, missense and nonsense SNPs in the full VCF using SNPEff ^52^.

### Demographic Modeling

We inferred the demographic history of *M. pusilla* using the diffusion approximation method implemented in moments ^16^. The analysis was based on the two-dimensional joint site frequency spectrum (2D-SFS) constructed from 4D sites. We defined the two populations: “Population 1” (n=11) and “Population 2” (n=2). We fitted a demographic model of population splitting with subsequent symmetric migration to simulate an ancestral population that splits at time (T) into two daughter populations, which then exchange migrants. The model was optimized to estimate the effective population sizes of Population 1 (N1) and Population 2 (N2), the split time (T), and the migration rate (M). The population-scaled mutation rate, Theta (4*Ne*μ), was also estimated from the data.

### Phylogenetic Tree Construction

We performed a maximum likelihood (ML) phylogenetic analysis on all *M. pusilla* isolates using a PHYLIP-formatted alignment derived from the graph-derived 4D site VCF. Of the 180,518 sites, 147,244 were phylogenetically informative. We used IQ-TREE (v2.2.0) ^53^ to conduct the tree search and inference with the General Time Reversible (GTR) model, incorporating empirical base frequencies (+F) and an ascertainment bias correction for SNP data (+ASC). Branch support was assessed using 1,000 ultrafast bootstrap replicates ^54^. The split between Population 1 and Population 2 received 100% bootstrap support. Eight of ten internal branches had 100% support, while two branches within Population 1 received 61% and 70% support.

### LD Decay Analysis

We excluded out strains RCC1749 and RCC3052 from the following analysis due to their divergence from the rest of the strains, *i.e.,* they are population 2 samples. Using the 11 individuals of the *M. pusilla* Population 1 4D VCF, we performed LD decay analysis, using VCFtools (v0.1.16) ^55^, we calculated the squared correlation coefficient (r²) for all SNP pairs located on the same chromosome and within a 100 kb window of each other. The resulting pairwise r² values were then averaged across 25 bp distance bins to visualize the decay of LD with physical distance.

### Recombination Rate Analysis of Introner-containing Genomic Features

We inferred fine-scale recombination rates for Population 1 with pyrho v0.2.0 ^16,24^ from phased, biallelic SNPs divided into separate VCFs for the 19 CCMP1545 scaffolds. A two-locus likelihood table was generated using a mutation rate of 9.8 × 10⁻¹⁰ substitutions per site per generation and a two-epoch demographic history simulation. Final maps were inferred independently for each scaffold with pyrho optimize, using phased haplotypes (--ploidy 1), a likelihood window of 125 SNPs and a block penalty of 150. We used the CCMP1545 Pyrho recombination map to project onto RCC1749 using the MUMmer whole-genome alignment between the two assemblies. Pyrho intervals overlapping aligned regions were transformed to RCC1749 coordinates while accounting for forward, reverse, and split alignments, with the original recombination-rate estimates retained. Pyrho output was interpreted as a piecewise-constant estimate of the per-base, per-generation recombination rate between consecutive SNPs.

To compare recombination environments, exons from the CCMP1545 and RCC1749 reference annotations were merged within genes and partitioned into introner-containing and exonic regions. Introners separated by no more than 10 kb within the same gene were grouped into clusters, and a 5 kb window was centered on each cluster midpoint. Exonic regions remaining after subtraction of introner clusters were tiled with non-overlapping windows of up to 5 kb; terminal windows shorter than 2.5 kb were excluded. For each analysis window, the recombination rate was calculated as the overlap-length-weighted mean of all intersecting pyrho intervals. Windows within the mating-type region on chromosome 2 (49,808–1,730,591 bp) were excluded.

### Population 1 vs. Population 2 introner genomic correlation

We assessed the correlation of introner density distributions across aligned genomic regions to determine whether introner insertion patterns were shared between homologous sequences in CCMP1545 and RCC1749. We used MUMmer ^42^ whole-genome alignments to define corresponding, non-overlapping windows (1, 5, 10, 20, and 50 kb) between the CCMP1545 reference and RCC1749 query genomes. For each window pair, we calculated the introner density as the ratio of introner count to window size, normalized to introners per kilobase. We excluded windows containing exclusively fixed introners (introners present in both strains) to focus on variable introner distributions. We computed Spearman rank correlation coefficients and associated p-values for each window size independently.

### Introner Genetic Diversity Estimation

We estimated the genetic diversity across orthologous introner loci by calculating the genetic divergence of fixed loci (Dxy) between Population 1 and Population 2, π within fixed loci in Population 1 and Population 2, and π across polymorphic loci in Population 1. We excluded any groups of loci where the introner was not callable due to insufficient read coverage. Consensus introner flanking regions were constructed and aligned in an identical approach as 4-fold degenerate regions. Diversity was computed between and within Population 1 vs. Population 2 multiple sequence alignments in three groupings: π(Population 1), π(Population 2) and Dxy(Population 1 vs. Population 2). Diversity near polymorphic Population 1 loci were calculated in three groupings: π(present), π(absent) and π(present vs. absent. We additionally computed Dxy and π for orthologous introner loci bodies, following the same procedure as described above.

### Introner and canonical intron gain & loss rate inference

To infer introner gain and loss dynamics, we modeled the Population 1 introner presence/absence spectrum as a demographic-SFS-scaled mixture of recent gains and losses. The workflow fits a one-population moments demographic model to the folded 4D SFS, and tabulates a two-state SFS for introner loci, with bins indexed by the number of Population 1 samples carrying the introner-present state. Our MLE model, based on ^56^, treats the observed segregating counts *y_i_* for present-count bins i = 1, …, n-1, as independent Poisson random-field counts. Let *a_i_* be the unfolded neutral SFS shape at bin i under the fitted demographic model.

The expected contribution to bin i for a gain event is θ_λ_ *a_i_*. For a loss, the absent allele is derived and the present-count bin i corresponds to the absent-derived count n - i, giving an expected contribution θ_µ_ *a_n-i_*. Thus, the fitted mean is *m*(θ_λ_, θ_µ_) = θ_λ_ *a_i_* + θ_µ_ *a_n-i_*, and the model estimates θ_λ_ and θ_µ_ by minimizing the negative Poisson log-likelihood – 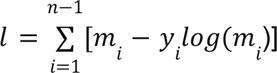 and optimizing on log-transformed θ values for positivity. The same procedure was applied to matched canonical introns, and the resulting θ_λ_ and θ_µ_ estimates were normalized by the number of callable loci in each class so that introner and canonical intron gain/loss rates could be compared on a per-locus basis.

### Selective Sweep Analysis

We constructed a Population 1 allele-frequency dataset from fourfold-degenerate SNPs, retaining biallelic segregating sites with sufficient genotype calls across Population 1 samples and excluding the CCMP1545 mating-type region. A folded empirical site-frequency spectrum was estimated genome-wide with SweepFinder2 ^57^ and used as the neutral frequency spectrum for composite-likelihood-ratio (CLR) scans. CLR values were calculated at 1 kb grid intervals across eligible CCMP1545 contigs, and high-CLR sweep-like regions were defined from grid points exceeding the empirical 99th percentile of the genome-wide CLR distribution, merging adjacent high-CLR grid points within 2 kb. We then compared the genomic positions of fixed and polymorphic Population 1 introners, and regular spliceosomal intron controls to the called SweepFinder2 regions. For each locus class, we calculated the fraction of loci overlapping sweep-like regions and assigned each locus the nearest SweepFinder2 CLR value. Significance of sweep-region overlap was evaluated by permutation, sampling the same number of positions from the eligible non-mating-type genomic space and comparing the observed overlap fraction to the resulting null distribution.

### R2C2 Full Length Isoform Sequencing and Analysis with Mandalorion

We followed the R2C2 protocol ^58^ to produce full-length isoform libraries. Briefly, we circularized the RNA-seq cDNA libraries via Gibson assembly (NEBuilder HiFi) using a short, pre-annealed double-stranded DNA splint overlapping the cDNA ends. To remove uncircularized molecules, we digested the reaction with ExoI, ExoII, and Lambda Exonuclease (all NEB) for 16 hours at 37°C, then heat-inactivated the enzymes for 20 minutes at 80°C. We cleaned the reaction with SPRI beads at a 1:0.85 ratio.

We used the clean, circularized library as a template for rolling circle amplification (RCA) with Phi29 polymerase (NEB) and a random hexamer primer for 18 hours at 30°C, followed by heat inactivation for 10 minutes at 65°C. We then debranched the Phi29 reaction using T7 endonuclease for 2 hours at 37°C and cleaned and concentrated the product with a NEB Monarch DNA clean and concentrator column. We size-selected the resulting R2C2 library for DNA fragments larger than 3 kb using ProNex beads (Promega) and quantified DNA concentration with a Qubit fluorometer.

We sequenced the multiplexed R2C2 library on an ONT PromethION R10.4 flow cell and basecalled reads with the Dorado basecaller using model dna_r10.4.1_e8.2_400bps_sup@v5.0.0. The resulting raw reads were converted into consensus reads and demultiplexed using C3POa (v3.2). Based on these demultiplexed consensus reads, Mandalorion (v4.6) was used to identify and quantify high-confidence isoforms.

We refined the initial Mandalorion isoform calls using SQANTI3_QC ^59^ using default parameters with the addition of “--isoAnnotLite” to attempt to liftover CDS features from the original gff3 file.

### Isoform Usage Analysis

We quantified isoform expression evenness using Shannon diversity metrics calculated from SQANTI3-classified isoforms across CCMP1545, RCC1614 and RCC1749. For each gene with at least two isoforms, we computed the Shannon index to measure overall isoform diversity and Shannon evenness to assess the proportionality of isoform expression independent of isoform number. We filtered isoforms to high-confidence categories (full-splice-match, novel-in-catalog, novel-not-in-catalog) and compared Shannon metrics between genes dominated by annotated (FSM) versus novel isoforms using Mann-Whitney U tests.

To test whether introner gain is associated with alternative splicing within genes, we fit a conditional Poisson model with gene fixed effects to the number of alternative isoforms observed for each gene *g* in strain *s*:

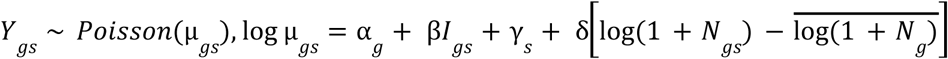

where *Y_gs_* is the number of isoforms beyond the first, *I_gs_* is the number of introners currently in the gene, γ_s_ are fixed strain effects, and *N_gs_* is the total long-read count, centred within each gene to account for sequencing depth. The gene effects α_g_ are removed by conditioning on each gene’s total isoform count across strains, so β is estimated only from differences in introner number among strains carrying the same gene.

Finally, we tested whether introner-containing genes produced a greater proportion of isoforms predicted to undergo nonsense-mediated decay. SQANTI3-classified, multi-exon isoforms with an NMD prediction were aggregated into NMD-positive and NMD-negative counts for each gene and strain. To test whether introner-containing genes produce a greater share of isoforms predicted to undergo nonsense-mediated decay (NMD), we fit a binomial generalized estimating equation (GEE) to the fraction of NMD-evaluable isoforms predicted to be NMD targets for each gene *g* in strain *s*:

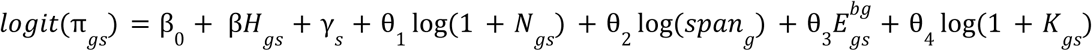

where π_gs_ is the expected NMD-positive fraction and *H_gs_* indicates whether the gene contains at least one introner. The covariates are fixed strain effects (γ_s_), total long-read count (*N_gs_*), gene span, the number of isoforms (*K_gs_*), and a background exon count, 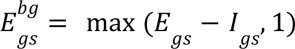, where *E_gs_* is the number of annotated exons and *I_gs_* the number of introners. Subtracting introners means the control for gene architecture does not absorb exons created by introner splicing. Observations were weighted by the number of NMD-evaluable isoforms. Correlation among strains of the same gene was modelled with an exchangeable working correlation, and inference used robust (sandwich) standard errors. The effect of introner presence is reported as the odds ratio e^β^.

### Expression and Splicing Analysis

To test whether introner number is associated with gene expression, we modelled RNA-seq read counts at two levels. First, to estimate the association across genes, we fit a negative binomial generalized estimating equation (GEE) to the read count of gene *g* in strain *s* and replicate *r*:

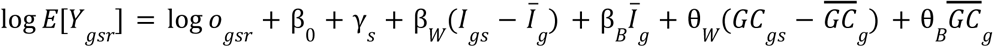

where *Y_gsr_* is the raw read count, *o_gsr_* is the median-ratio size factor (included as an offset), γ_s_ are fixed strain effects, and *I_gs_* is the current introner count. The introner count is split into its gene mean across strains, 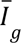, and the deviation from that mean, 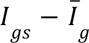. The between-gene coefficient β_B_ therefore compares genes with different average introner numbers, and the within-gene coefficient β_W_ compares strains carrying the same gene. GC content was split into between- and within-gene components in the same way. The variance was modelled as µ + αµ^2^, with α fixed at the dispersion estimated between replicates. Second, to estimate the effect of introner gain within genes, we fit a Poisson pseudo-likelihood model with gene fixed effects:

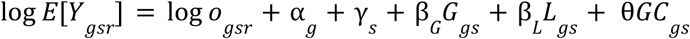

where *G_gs_* is the number of introners present in strain *s* but absent at the orthologous locus in the CCMP1545 reference (gains relative to the reference), and *L_gs_* is the number present in the reference but absent in strain *s* (losses relative to the reference). The gene effects α_g_ were removed by conditioning on each gene’s total count, and standard errors were clustered by gene. This model was restricted to genes observed in at least two strains in which every introner presence or absence call was resolved. Mating-type-region genes were excluded from both models.

We compared splicing efficiency between fixed and polymorphic introners byquantifying intron retention from reads crossing the 5′ or 3′ splice boundaries and reads supporting the exact splice junction. Retention was calculated as ((U_5+U_3) / (U_5+U_3+2S)), where (U_5) and (U_3) are unspliced boundary-crossing counts and (S) is exact junction support. Retained and spliced read counts were analyzed with a beta-binomial regression including intron class, gene expression, their interaction, and RNA-seq replicates.

### GO Enrichment Analysis

We compiled a CCMP1545 gene-to-GO annotation set by merging direct GO annotations from the reference annotation file (Phytozome citation) with GO terms inferred from Pfam/InterPro2GO, KEGG Orthology, TAIR ortholog, PANTHER, and eggNOG-mapper annotations. GO terms were standardized and propagated to ontology ancestors using the GO ontology. Introner-associated gene sets were defined from the introner genotype matrix, including genes containing any present introner, ancestral shared introners, likely independent insertions, Population 1-polymorphic introners, Population 1-fixed introners, Population 2-fixed introners, and introners belonging to each sequence family.

For each gene set, we tested GO-term enrichment and depletion relative to the background of all GO-annotated CCMP1545 genes using two-sided Fisher’s exact tests, requiring at least five background genes per GO term. P-values were corrected across all group-term tests using the Benjamini-Hochberg false discovery rate procedure, with significance defined as global FDR < 0.05. To control for the greater opportunity for longer coding sequences to contain introners, significant GO enrichments were further evaluated with CDS-length-weighted empirical permutations: for each introner group, we randomly sampled the observed number of GO-annotated study genes from the GO/CDS-eligible background with probability proportional to CDS length, repeated this procedure 1,000,000 times, and calculated directional empirical P-values for enrichment or depletion with a +1 correction.

## Data and Code Availability

All code used for data processing, analysis, statistics and visualization is available from the project github at https://github.com/ccondon894/mpusilla_introner_project. The raw data produced for this project can be obtained from bioproject PRJNA1564773. RNAseq data produced for the reference strain, CCMP1545, previously ^20^ is available from bioproject PRJNA1366634.

## AI Acknowledgement

AI tools were used to develop code and for proofreading text. They did not generate any content and all AI-generated elements have been reviewed by the authors.

## Supplementary

**Figure S1:**
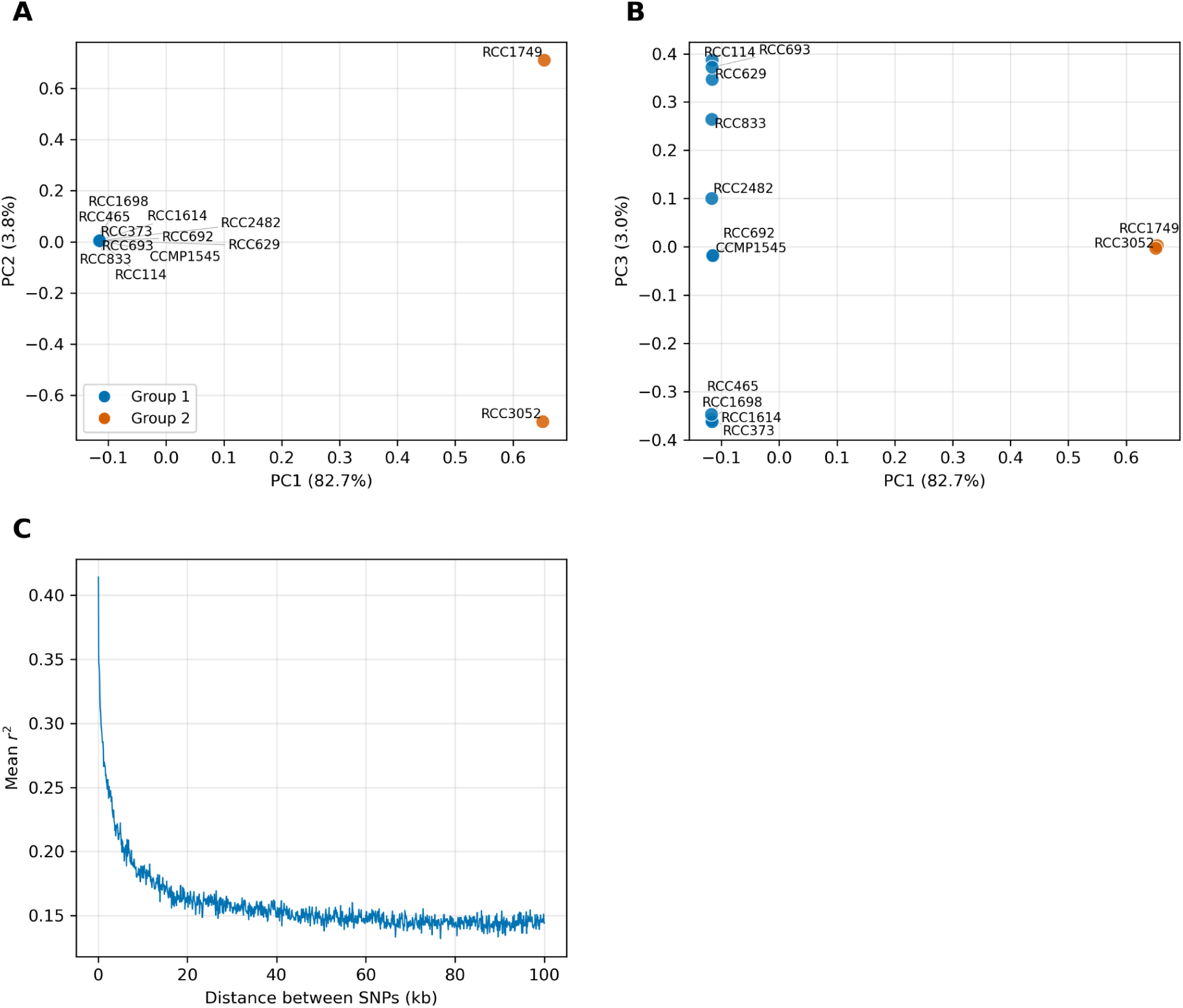
(A-B) Principal component analysis of *M. pusilla* isolates. PCA across all 13 isolates using 11,085 LD-pruned SNPs at fourfold-degenerate sites, excluding the mating-type region. Panels show PC1 versus PC2 and PC1 versus PC3; axes indicate the proportion of variance explained. Blue and red points represent Population 1 and Population 2, respectively. **(C) Linkage disequilibrium decay within Population 1.** Mean pairwise linkage disequilibrium (r^2^) between callable, polymorphic 4D SNPs separated by up to 100 kb across the 11 Population 1 isolates, excluding the mating-type region. Values were averaged in 10-kb distance bins, revealing a decline from a mean (r^2^) of approximately 0.23 in the first bin to a background of approximately 0.14 at longer distances.

**Figure S2:**
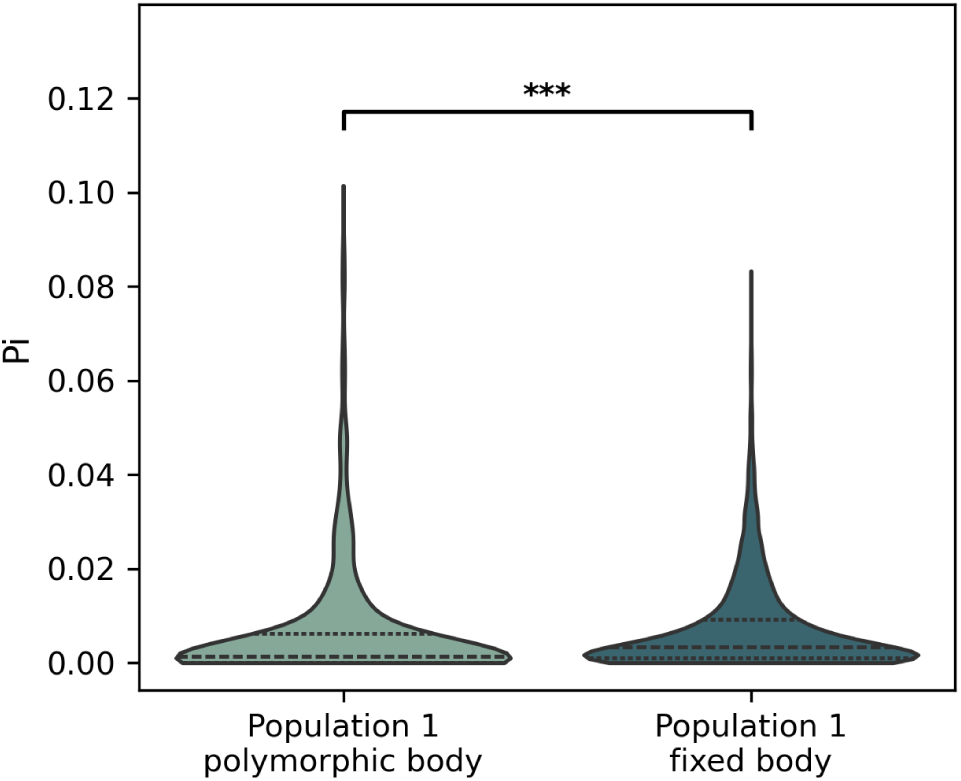
Nucleotide diversity within introner bodies for polymorphic and fixed introners in Population 1. Each violin shows the distribution of per-locus pairwise nucleotide diversity (π) among the strains carrying each introner body, for polymorphic and fixedPopulation 1 introner loci.

**Figure S3:**
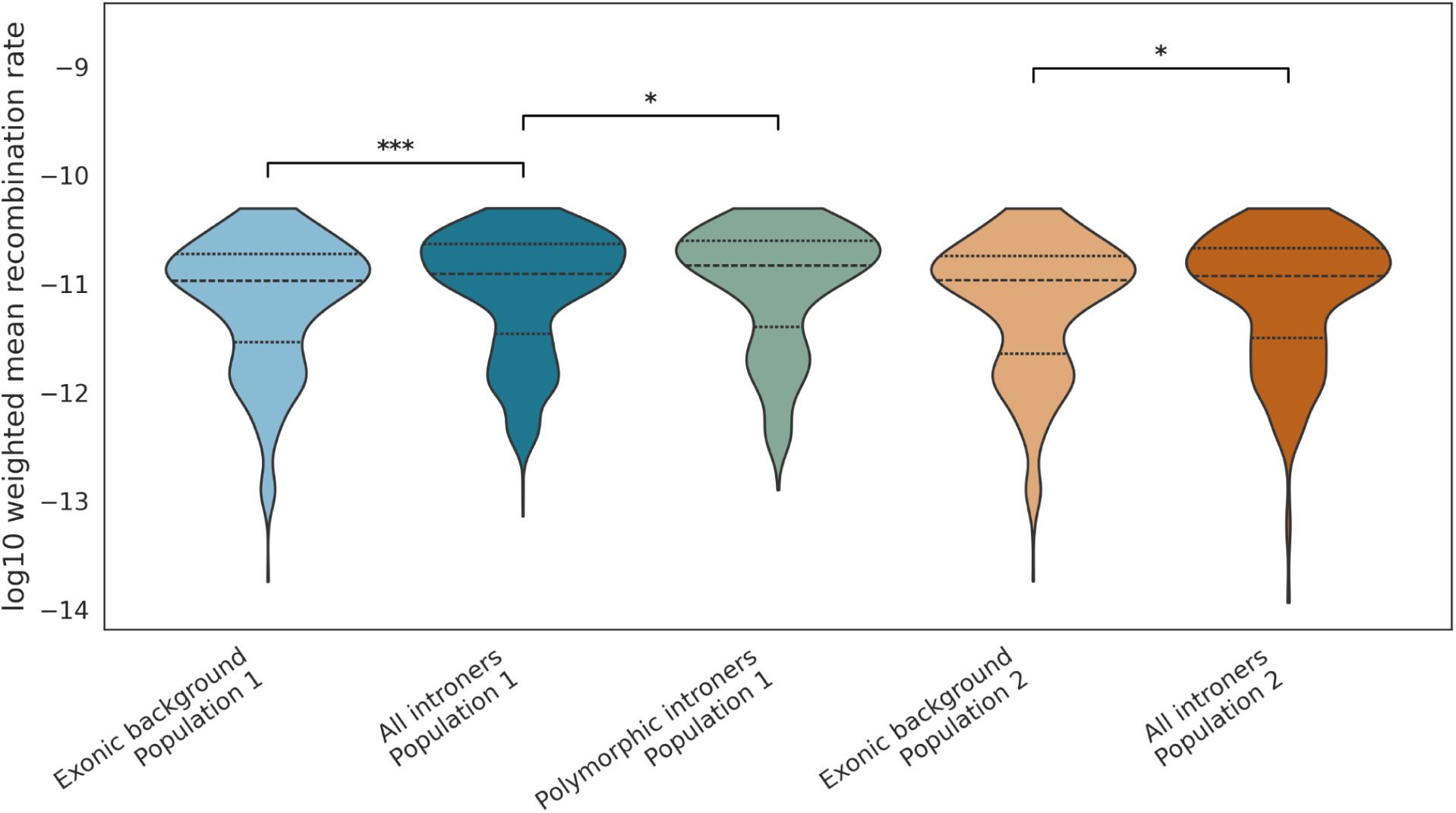
Recombination rates across introner-associated genomic categories. Violin plots show log₁₀ weighted mean recombination rates in selected 5-kb exonic-background and introner-associated windows from Populations 1 and 2. Horizontal lines indicate quartiles; significance bars show Bonferroni-corrected two-sided Mann–Whitney U tests (*(p<0.05), `**`(p<0.01), `***` (p<0.001)).

**Figure S4:**
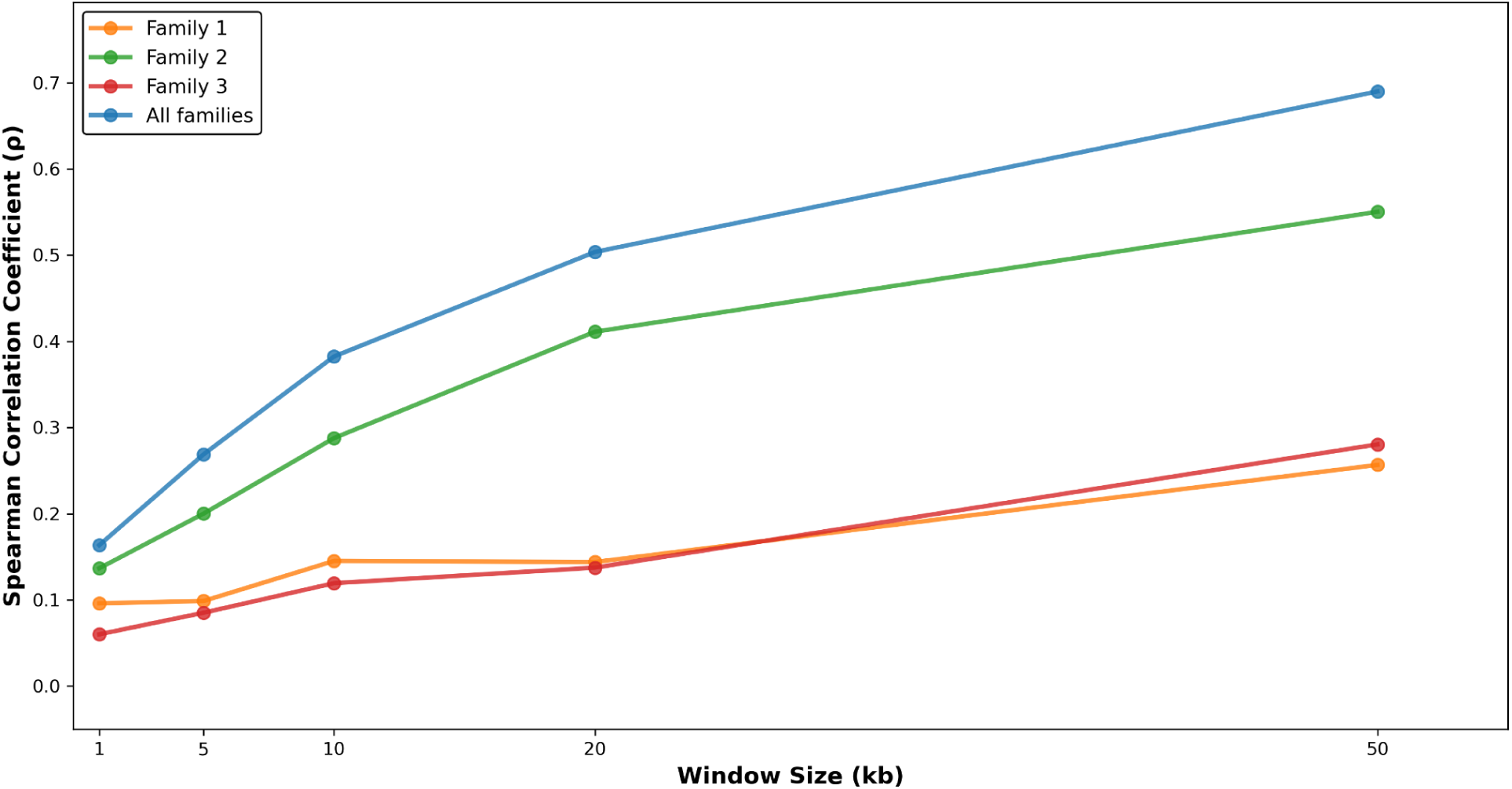
Correlation of introner density between the CCMP1545 and RCC1749 genomes across genomic scales. Spearman’s rank correlations between introner densities in corresponding MUMmer-aligned genomic windows of CCMP1545 and RCC1749 at window sizes of 1, 5, 10, 20, and 50 kb. Correlations are shown for all introner families combined and separately for families 1–3; families with insufficient data were omitted.

**Table S1:** *M. pusilla* isolate metadata. All isolates are members of *Micromonas* Clade D sensu Simmons et al. MBE, i.e., *M. pusilla*.

| Strain | Sampling Ocean | Sampling regional sea | Sampling site | Sampling country | lat. | lon. | Sampling date | Date entered catalog | Group |
|---|---|---|---|---|---|---|---|---|---|
| RCC2482 | Mediterranean Sea | Tyrrhenian Sea | Gulf of Naples | Italy | 40.79 | 14.34 | 1993-06-01 | 2011-04-14 | 1 |
| RCC833 | Atlantic Ocean | Gulf of Mexico | USA | USA | 27.7 | -91.3 | 2004-04-20 | 2005-03-10 | 1 |
| RCC114 | Atlantic Ocean | NA | East coast USA | USA | 41.52 | -70.67 | 1964-06-18 | 1998-11-01 | 1 |
| RCC693 | Atlantic Ocean | North Sea | Germany | Germany | 54.18 | 7.9 | 2001-01-17 | 2003-10-06 | 1 |
| RCC629 | Atlantic Ocean | North Sea | Germany | Germany | 54.18 | 7.9 | 2001-01-17 | 2002-10-22 | 1 |
| CCMP1545 | Atlantic Ocean | English Channel | near Plymouth | UK | 50.36 | -4.17 | 1950-01-01 | 2005-07-04 | 1 |
| RCC692 | Atlantic Ocean | North Sea | Germany | Germany | 54.18 | 7.9 | 2001-06-19 | 2003-10-06 | 1 |
| RCC373 | Atlantic Ocean | Baltic Sea | Norway | Norway | 58.18 | 9.1 | NA | 2001-03-01 | 1 |
| RCC465 | Atlantic Ocean | English Channel | Brtianny coast | France | 48.75 | -3.95 | 2001-06-13 | 2002-03-04 | 1 |
| RCC1614 | Atlantic Ocean | North Sea | Norway | Norway | 56.98 | 3.98 | 2007-07-14 | 2008-07-31 | 1 |
| RCC1698 | Atlantic Ocean | North Sea | Norway | Norway | 56.32 | 4.32 | 2007-07-24 | 2009-01-23 | 1 |
| RCC3052 | Pacific Ocean | South East Pacific | Chile upwelling | Chile | -33.38 | -71.7 | 2012-01-17 | 2013-04-15 | 2 |
| RCC1749 | Atlantic Ocean | English Channel | Brittany Coast | France | 48.72 | -3.97 | 2007-07-18 | 2009-05-26 | 2 |

**Table S2:** Illumina genomic sequencing data for *M. pusilla* isolates. Sequencing stats for the 12 newly sequenced study isolates. Individual-read counts include both mates; M denotes millions of reads or read pairs. Yield is reported in gigabases (Gb).

| Strain | Population | Read pairs | Individual reads | Mean length (bp) | Length range (bp) | Yield (Gb) | Depth (×) | BioProject | BioSample |
|---|---|---|---|---|---|---|---|---|---|
| RCC114 | 1 | 21,726,013 | 43,452,026 | 151 | 151–151 | 6.561 | 298.2 | PRJNA1564773 | SAMN65419862 |
| RCC1614 | 1 | 29,786,862 | 59,573,724 | 151 | 151–151 | 8.996 | 408.9 | PRJNA1564773 | SAMN65419863 |
| RCC1698 | 1 | 26,972,536 | 53,945,072 | 151 | 151–151 | 8.146 | 370.3 | PRJNA1564773 | SAMN65419864 |
| RCC2482 | 1 | 21,420,377 | 42,840,754 | 145.23 | 40–151 | 6.222 | 282.8 | PRJNA1564773 | SAMN65419865 |
| RCC373 | 1 | 22,146,978 | 44,293,956 | 151 | 151–151 | 6.688 | 304 | PRJNA1564773 | SAMN65419866 |
| RCC465 | 1 | 31,243,488 | 62,486,976 | 151 | 151–151 | 9.436 | 428.9 | PRJNA1564773 | SAMN65419867 |
| RCC629 | 1 | 25,117,837 | 50,235,674 | 148.92 | 36–151 | 7.481 | 340 | PRJNA1564773 | SAMN65419868 |
| RCC692 | 1 | 35,595,716 | 71,191,432 | 151 | 151–151 | 10.75 | 488.6 | PRJNA1564773 | SAMN65419869 |
| RCC693 | 1 | 21,699,448 | 43,398,896 | 148.98 | 40–151 | 6.465 | 293.9 | PRJNA1564773 | SAMN65419870 |
| RCC833 | 1 | 56,920,441 | 113,840,882 | 151 | 151–151 | 17.19 | 781.4 | PRJNA1564773 | SAMN65419871 |
| RCC1749 | 2 | 217,314,393 | 434,628,786 | 151 | 151–151 | 65.629 | 2983.1 | PRJNA1564773 | SAMN65419872 |
| RCC3052 | 2 | 19,629,903 | 39,259,806 | 147.8 | 40–151 | 5.803 | 263.8 | PRJNA1564773 | SAMN65419873 |

**Table S3:** Assembly and annotation statistics for *M. pusilla* genomes used in downstream analyses. Statistics describe the processed, graph-derived genome sequences for the 13 study strains. Scaffolds correspond to FASTA sequence records; contigs were defined by splitting scaffolds at runs of ≥ 10 ambiguous bases (Ns). Sequence counts include only scaffolds or contigs >10 kb, whereas assembly sizes and N50 values include all sequences. Gene-model counts represent retained reference-protein-guided annotations.

| Strain | Population | Sequence origin | Span (Mb) | Scaffolds >10 kb | Contigs >10 kb | Scaffold N50 (bp) | Contig N50 (bp) | Ns (%) | Gene models | Assembly accession |
|---|---|---|---|---|---|---|---|---|---|---|
| CCMP1545 | 1 | published CCMP1545 reference assembly | 21.9455 | 19 | 297 | 1,183,541 | 102,964 | 0.9519 | 10,648 | SAMN02953743 (Phytozome v3.0, ID 228) |
| RCC114 | 1 | Local *de novo* assembly | 21.9613 | 19 | 297 | 1,182,977 | 103,519 | 0.9512 | 10,568 | NA |
| RCC1614 | 1 | Local *de novo* assembly | 21.95 | 19 | 297 | 1,182,026 | 103,379 | 0.9517 | 10,588 | NA |
| RCC1698 | 1 | Local *de novo* assembly | 21.9419 | 19 | 297 | 1,182,326 | 103,220 | 0.9521 | 10,578 | NA |
| RCC2482 | 1 | Local *de novo* assembly | 21.947 | 19 | 297 | 1,182,776 | 103,321 | 0.9519 | 10,579 | NA |
| RCC373 | 1 | Local *de novo* assembly | 21.9438 | 19 | 297 | 1,181,519 | 103,196 | 0.952 | 10,583 | NA |
| RCC465 | 1 | Local *de novo* assembly | 21.9461 | 19 | 297 | 1,181,953 | 103,028 | 0.9519 | 10,582 | NA |
| RCC629 | 1 | Local *de novo* assembly | 21.9793 | 19 | 297 | 1,184,757 | 103,441 | 0.9505 | 10,572 | NA |
| RCC692 | 1 | Local *de novo* assembly | 21.9446 | 19 | 297 | 1,183,296 | 103,118 | 0.952 | 10,610 | NA |
| RCC693 | 1 | Local *de novo* assembly | 21.9792 | 19 | 297 | 1,184,482 | 103,559 | 0.9505 | 10,572 | NA |
| RCC833 | 1 | Local *de novo* assembly | 21.9545 | 19 | 297 | 1,183,216 | 103,439 | 0.9515 | 10,597 | NA |
| RCC1749 | 2 | Nanopore *de novo* assembly | 19.4412 | 26 | 26 | 944,548 | 944,548 | 0 | 8,027 | SAMN65419872 |
| RCC3052 | 2 | Local *de novo* assembly | 16.0882 | 19 | 19 | 898,725 | 898,725 | 0 | 7,128 | NA |

**Table S4:** Significant GO terms enriched or depleted in *M. pusilla* groups or in introner family groups.

| **Term name** | **Introner class** | **Observed genes** | **log2 fold enrichment** | **Empirical p** | **Empirical FDR** |
|---|---|---|---|---|---|
| structural constituent of ribosome | Pop1 fixed | 0 |  | 1.00E-06 | 1.06E-05 |
|  | Pop2 fixed | 0 |  | 1.64E-02 | 2.33E-02 |
|  | Family 2 | 5 | -2.97 | 1.60E-04 | 3.66E-04 |
| ribosome | Pop1 fixed | 8 | -2.47 | 2.70E-05 | 1.07E-04 |
|  | Family 2 | 15 | -1.77 | 1.48E-03 | 2.51E-03 |
| ribonucleoprotein complex | Pop1 fixed | 56 | -0.78 | 7.01E-04 | 1.28E-03 |
|  | Pop2 fixed | 10 | -1.50 | 8.47E-04 | 1.53E-03 |
|  | Family 2 | 65 | -0.76 | 2.54E-04 | 5.25E-04 |
| DNA-templated transcription | Family 2 | 15 | -1.28 | 1.00E-06 | 1.06E-05 |
| transcription regulator activity | Pop2 fixed | 1 | -3.84 | 1.90E-05 | 8.20E-05 |
|  | Family 2 | 30 | -0.91 | 9.30E-05 | 2.27E-04 |
| protein targeting to vacuole | Pop1 fixed | 20 | 1.39 | 3.30E-05 | 1.15E-04 |
|  | Family 2 | 24 | 1.45 | 1.00E-06 | 1.06E-05 |
| vacuolar transport | Family 2 | 37 | 0.95 | 1.10E-05 | 5.81E-05 |
| regulation of SNARE complex assembly | Pop1 fixed | 9 | 1.74 | 5.10E-05 | 1.45E-04 |
|  | Family 2 | 10 | 1.69 | 3.00E-05 | 1.08E-04 |
| catalytic activity | Pop1 fixed | 877 | 0.21 | 1.60E-05 | 7.07E-05 |
|  | Pop2 fixed | 281 | 0.33 | 1.30E-05 | 6.33E-05 |
|  | Family 2 | 989 | 0.18 | 3.15E-04 | 6.11E-04 |
| small molecule metabolic process | Family 2 | 256 | 0.31 | 1.00E-06 | 1.06E-05 |
| water-soluble vitamin metabolic process | Pop2 fixed | 13 | 1.90 | 5.00E-06 | 3.80E-05 |
| oxidoreductase activity | Pop2 fixed | 18 | 1.42 | 5.40E-05 | 1.51E-04 |
| regulation of cytokinetic process | Family 1 | 4 | 3.78 | 1.00E-05 | 5.43E-05 |
| regulation of cell septum assembly | Family 1 | 4 | 3.78 | 1.00E-05 | 5.43E-05 |
| division septum assembly | Family 1 | 4 | 3.78 | 2.20E-05 | 9.09E-05 |
| regulation of actomyosin structure organization | Family 1 | 4 | 3.52 | 3.40E-05 | 1.15E-04 |
| Ras protein signal transduction | Family 1 | 5 | 3.10 | 4.40E-05 | 1.34E-04 |
| regulation of exit from mitosis | Family 1 | 4 | 3.52 | 5.70E-05 | 1.57E-04 |

**Table S5:**
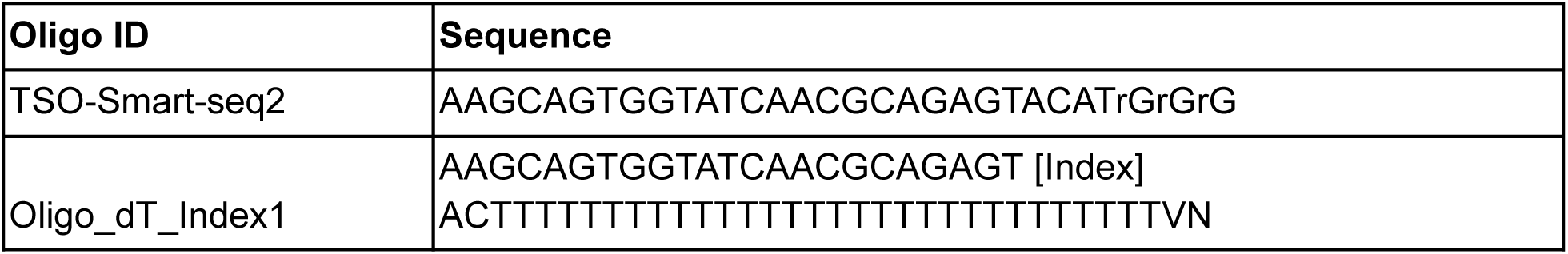
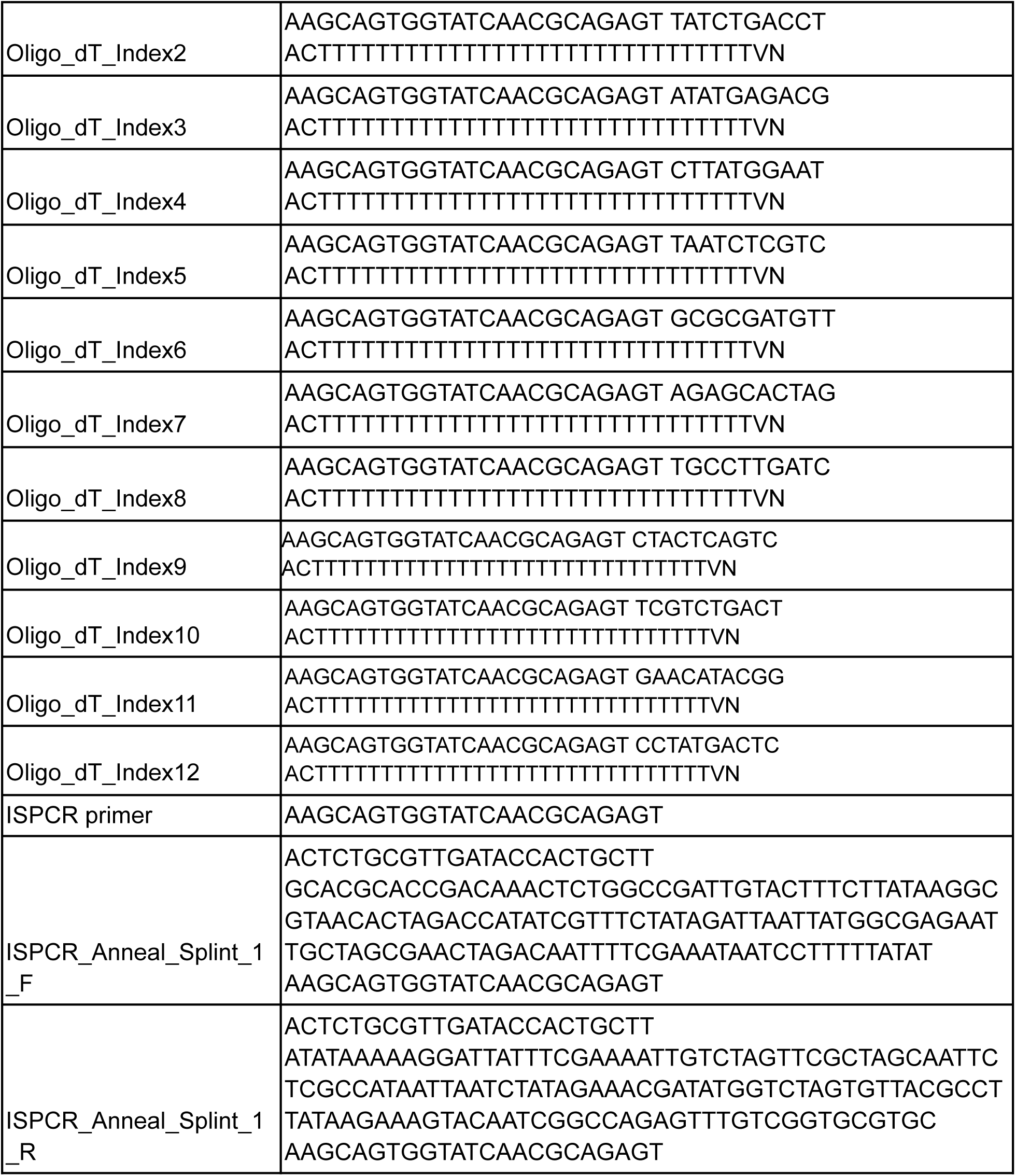
Oligonucleotides used in cDNA library construction. Index corresponds to a random 8 nucleotide sequence unique to each replicate library.

